# Local Destabilization Yields Substrate-Specific Alterations in Disease Variants of Human Glutamine Synthetase

**DOI:** 10.64898/2026.12.06.771785

**Authors:** Emilio Mejia, Markus C. B. Tecson, Katherine Martinez, Regina Leyva Roman, Nathaniel Bazan, Lucky Gurung, Hiroki Yamamura, Amie Trinh, Anushree Bhattacharya, Ryan Leung, Rowan Jacobs, Angel Arada, Andrew A. Bautista, Rawan J. Bakhit, Tymesha N. Bovell, Nicole Y. Gutierrez, Sara A. Money, Jeremy Nguyen, Vanessa Robles, Katrina C. Rosello-Duenas, Adrial K. H. To, Ever S. Vasquez-Portillo, Heyam W. Zaghoul, Erin Thompson, Emma C. Carroll, Eric R. Greene

**Affiliations:** Department of Chemistry and Biochemistry. San Francisco State University; JSR Corporation; Department of Chemistry and Biochemistry. San Jose State University; Department of Bioengineering, University of California San Francisco; Now at Octant Bio

## Abstract

Disease-associated variants of essential enzymes diminish, but do not eliminate, activity, making them natural probes of how sequence shapes the conformational landscape that governs catalysis. Human glutamine synthetase (GS), the sole enzyme of *de novo* glutamine synthesis and a major route of ammonia detoxification, carries pathogenic variants that cause severe, often fatal, disease. Here, we combined steady-state kinetics, differential scanning fluorimetry, and matched cryo-electron microscopy (cryo-EM) structures of apo, turnover, and transition-state complexes between 2.2 - 2.8 Å resolution to define how four variants at R324 and R341 impair GS. All variants assembled into decameric complexes with *k_cat_* values within 3.3-fold of wild-type and displayed only modest changes in thermal stability;yet, each mutation raised the *K_M_* for a specific substrate by up to 36-fold. The R341C variant led to disorder in Helix8, the substrate-gating E-flap, and adjacent regions, which form the glutamate binding site, in the apo and turnover states, but, adopted a wild-type-like transition state, accounting for its 28-fold increase in *K_M,Glu_* with unimpaired *k_cat_*. R324C instead largely preserved wild-type-like apo ground state but induced heterogeneity in the β-grasp loop covering the ammonia binding site specifically in the transition state, consistent with its 36-fold increase in *K_M,NH4+_*. Additionally, R324C partially dissociated the decamer into constituent pentamers. These results show that these pathogenic GS variants act through local, state-specific structural disorder rather than global destabilization, and they illustrate how matched, multi-state cryo-EM datasets can resolve the local conformational changes that underlie disease in large enzymes.

## Introduction

Enzymes sample an ensemble of conformations as they bind substrates, carry out chemistry, and release products, and their amino acid sequence encodes the energy landscape that sets the relative populations of these states (Agarwal et al., 2020). Mutations outside the active site that reshape this landscape can therefore impair catalysis without directly altering the catalytic machinery (Campitelli et al., 2025; Dissanayake et al., 2025). Disease-associated variants of essential metabolic enzymes offer a natural window into this relationship, because they diminish, but not eliminate, activity to manifest a disease state rather than lethality; as such, these variants most likely perturb the native conformational landscape to induce an alteration in catalytic proficiency either through lowering effective enzyme concentration (faster degradation, lower thermodynamic and/or kinetic stability,etc), altering enzyme regulation, or by lowering intrinsic enzyme activity. Moonlighting function perturbation by mutation may also realize a disease state for certain metabolic enzymes where these functions are essential (Gupta & Uversky, 2023; Singh & Bhalla, 2020; Tecson et al., 2025). Biophysical analyses of disease inducing variants can offer insight towards which conformational features an enzyme relies on for efficient catalysis.

Human glutamine synthetase (GS) is an essential enzyme with known pathogenic variants that impair, but do not abolish, its function (Eisenberg et al., 2000; Johannes Häberle et al., 2005a; Villar et al., 2023). GS catalyzes the ATP-dependent condensation of glutamate and ammonia into glutamine in two sequential steps (Eisenberg et al., 2000). First, ATP phosphorylates the γ-carboxylate of glutamate to form a γ-glutamyl phosphate (GGP) intermediate. Then ammonia attacks GGP to yield glutamine, ADP, and inorganic phosphate. As the only enzyme that synthesizes glutamine *de novo* in humans, GS links nitrogen and carbon metabolism and is a major route for ammonia detoxification (Hakvoort et al., 2017; Soria et al., 2019). Consistent with this central role, GS activity is tightly regulated in organisms ranging from bacteria to humans (Eisenberg et al., 2000; Jones et al., 2024; Nguyen et al., 2016; Tecson et al., 2025; Van Nguyen et al., 2017; Zhao et al., 2026).

GS assembles as a decamer of two stacked pentameric rings, with each active site formed at the interface between adjacent subunits (Figure 1A). The active site adopts a bi-funnel shape in which ATP enters from one side and glutamate and ammonia from the other (Figure 1A). The glutamate/ammonia side is gated by a loop centered on Glu305, termed the E-flap, which controls substrate entry, product release, and closes over the active site to protect GGP from premature hydrolysis (Eisenberg et al., 2000). We recently showed that mutations within the E-flap raise the *K_M_* for both glutamate and ammonia (Greene et al., 2026). The two best-characterized disease residues, R324 and R341, lie adjacent to the E-flap near the glutamate binding site (Figure 1B).

**Figure 1.**
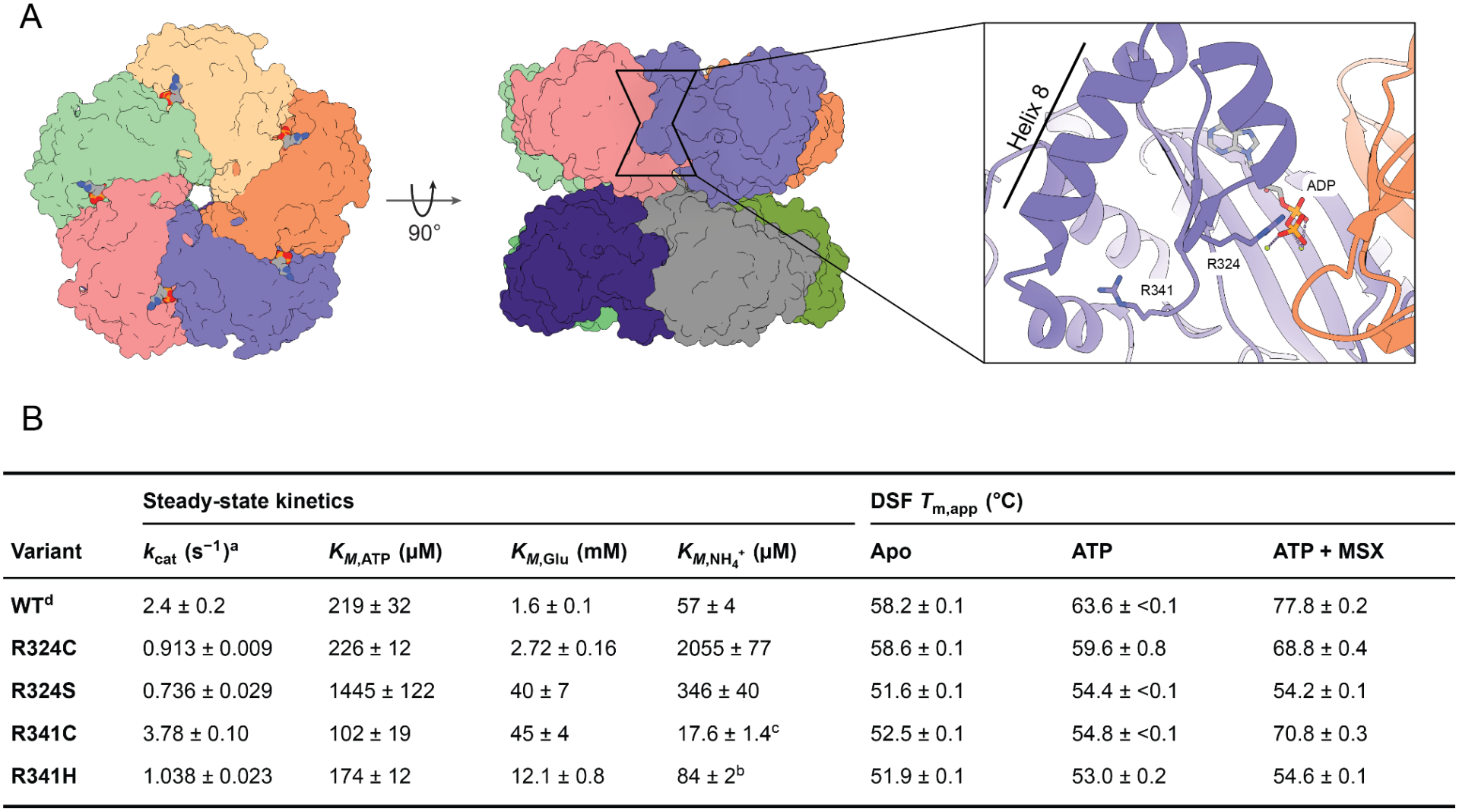
Pathogenic variants of GS impair activity more than stability. **A.** Top and side views of the human GS decamer (wild-type under turnover conditions; PDB 9OTO), colored by subunit, with ADP bound in each active site. The outline in the side view marks one active site, which forms at the interface between adjacent subunits. The inset shows the active site with bound ADP and the positions of R324 and R341 relative to Helix 8. **B.** Steady-state kinetic constants and differential scanning fluorimetry (DSF) apparent melting temperatures (T_m,app_) for wild-type GS and four pathogenic variants. Variant kinetic constants were measured with a coupled ATPase assay at 0.05 mg/mL enzyme and are given as best-fit values ± SE of the fit. For each variant, ^a^*k_cat_* is the highest apparent value among its ATP, glutamate and ammonia titrations. Wild-type constants are from Greene et al. (2026), measured at 0.01 or 0.1 mg/mL enzyme. ^c^Ammonia constants for R341C and R341H come from progress curves fit to the integrated Michaelis-Menten equation. ^b^For R341H, *K_M,NH4+_* could not be resolved directly because the starting ammonia concentration was below *K_M_*. The value shown is an effective *K_M_*, calculated as *k_cat_* ÷ (*k_cat_* / *K_M,NH4+_*) using *k_cat_*/*K_M,NH4+_* = 12.3 ± 0.1 mM⁻¹ s⁻¹ from the progress curves, with errors propagated. T_m,app_ is the maximum of the first derivative of the buffer-subtracted melt curve, reported as mean ± SD (n = 3).

Three pathogenic GS missense variants, R324C, R341C, and R324S, have been identified in patients with congenital GS deficiency (Johannes Häberle et al., 2005b; Spodenkiewicz et al., 2016). These rare but severe cases present with hyperammonemia, low systemic glutamine, and normal glutamate levels, together with brain malformations and epileptic encephalopathy; the affected children survived for 2 days (R324C), 4 weeks (R341C), and 6 years (R324S) (Johannes Häberle et al., 2005b; Spodenkiewicz et al., 2016). Molecular dynamics simulations by Frieg et al. predicted that these variants impair catalysis through loss of direct contacts with ATP and through destabilization of Helix8, which would compromise glutamate binding (Frieg et al., 2016). However, it is unclear how each variant alters substrate utilization, enzyme stability, and active-site conformation across the catalytic cycle.

Here, we combined steady-state kinetics, differential scanning fluorimetry (DSF), and cryo-electron microscopy (cryo-EM) to define how these four variants alter GS function. Each variant assembled into a decameric enzyme with modest changes in *k_cat_* but significant increases in *K_M_*. All variants were modestly destabilized relative to wild-type and displayed an attenuation of the pronounced thermal stabilization that wild-type GS gains in a transition-state-mimicking complex with ATP and methionine sulfoximine (MSX). Condition-matched cryo-EM structures of wild-type, R324C, and R341C GS under apo, turnover, and transition-state conditions revealed localized, state-dependent destabilization of the motifs that form each substrate pocket. In R341C, Helix8 and the glutamate binding pocket are disordered in the apo state but become ordered upon binding ATP and MSX only to lose order again under turnover conditions. By contrast, R324C resembles wild-type except in the transition-state complex, where a loop of the β-grasp domain that covers the ammonia binding pocket becomes disordered. Together, these results indicate that pathogenic GS variants act not through global misfolding or disrupted E-flap gating, but by locally destabilizing the substrate-specific conformations required for catalysis. This provides a mechanistic basis for GS deficiency and illustrates how single substitutions can reshape the conformational landscape of a multistep enzyme.

## Results

### Disease variants impair GS catalysis more than they destabilize the enzyme

We first asked whether the disease substitutions compromise GS by destabilizing the enzyme or by altering catalysis. In addition to the three variants identified in patients with GS deficiency (R324C, R324S, and R341C), we characterized R341H, a second substitution at R341. R324 lines the active site near the interface between monomers making contact with the β-phosphate of the bound nucleotide, and R341 is poised away from the active site towards Helix8, adjacent to but outside the E-flap (Figure 1A). Each variant was expressed in *E. coli* as a His_8_-SUMO fusion, cleaved with Ulp1 to yield scarless protein, and eluted from size exclusion chromatography predominantly as a decamer, with a minor pentameric population for R324C and R324S (Figure S3).

We measured steady-state kinetics with a coupled ATPase assay, titrating ATP, glutamate, and ammonia individually (Figure 1B; Figure S1). All four variants retained substantial turnover, with *k_cat_* values within 3.3-fold of wild-type (2.4 ± 0.2 s⁻¹; Greene et al., 2026), ranging from 0.74 s⁻¹ for R324S to 3.8 s⁻¹ for R341C. By contrast, each variant raised the *K_M_* for at least one substrate by 7.6- to 36-fold, each with a distinct, substrate-selective pattern. Both R341 variants principally raised *K_M,Glu_*, 28-fold for R341C (45 ± 4 mM vs. 1.6 ± 0.1 mM) and 7.6-fold for R341H (12.1 ± 0.8 mM). Interestingly, R341C had *K_M,ATP_* and *K_M,NH4+_* similar to wild-type (within 3-fold). R324C instead raised *K_M,NH4+_* 36-fold (2055 ± 77 µM vs. 57 ± 4 µM), while its *K_M,Glu_* and *K_M,ATP_* stayed within 1.7-fold of wild-type. R324S was the only variant to affect all three substrates, raising *K_M,Glu_* 25-fold, *K_M,ATP_* 6.6-fold, and *K_M,NH4+_* 6.1-fold. As a result, *k_cat_*/*K_M,Glu_* fell 17- to 81-fold for R324S, R341C, and R341H, and *k_cat_*/*K_M,NH4+_* fell 95-fold for R324C. Notably, *K_M,ATP_* was near wild-type for every variant except R324S, arguing against loss of ATP binding, as predicted by molecular dynamics simulations (Frieg et al., 2016), as the primary defect. The selective effects of R324C and the R341 variants also contrast with mutations within the E-flap, which raise *K_M_* for both glutamate and ammonia (Greene et al., 2026).

We next measured thermal stability by differential scanning fluorimetry (DSF) for the apo enzymes, with ATP, and in a transition-state-mimicking complex with ATP and MSX (Figure 1B; Figure S2). Wild-type GS had an apparent melting temperature (T_m,app_) of 58.2 ± 0.1 °C that increased by 5.4 °C with ATP and by 19.6 °C in the ATP + MSX complex. In the apo state, R324C was indistinguishable from wild-type (58.6 ± 0.1 °C), whereas R324S, R341C, and R341H were destabilized by 5.7 - 6.6 °C. All variants responded less to ligands than wild-type. ATP raised T_m,app_ by only 1.0–2.8 °C. In the ATP + MSX complex, R341C retained near-wild-type stabilization (+18.3 °C) and R324C about half of it (+10.2 °C), whereas R324S and R341H were stabilized by less than 3 °C, leaving their transition-state complexes about 23 °C less stable than that of wild-type.

Thus, every variant forms a decameric enzyme with an apo T_m,app_ well above physiological temperature (≥51.6 °C), so the modest destabilization we observe is unlikely to substantially increase the fraction of unfolded or misfolded GS in cells. The kinetic defects, by contrast, are large and substrate-specific, with up to 95-fold losses in catalytic efficiency for the affected substrate. Disease variants of GS therefore impair activity primarily by disrupting specific steps of catalysis rather than by global destabilization. We next asked what conformational changes gave rise to the substrate specific effects conferred by the R324C and R341C variants and chose to examine these by cryo-EM.

### R324C disrupts quaternary structure and destabilizes the ammonia binding site in the transition state

To understand the structural basis for these kinetic defects, we determined cryo-EM structures of R324C and R341C in three states along the reaction coordinate (Figure 2A): the apo enzyme; turnover conditions with saturating substrates, which capture the enzyme at its rate-limiting step; and a transition-state-mimicking complex formed with ATP and methionine sulfoximine (MSX). We focused on these two variants because they showed the largest single-substrate defects, for ammonia and glutamate respectively and their defects were solely specific to that substrate (Figure 1B). All reconstructions reached 2.2–2.8 Å resolution (FSC 0.143) with cFAR scores > 0.5 (Figures S5–S10) and were compared to our wild-type maps collected under matching conditions (Greene et al., 2026; PDB: 9OTO) and we collected a wild-type GS with ATP + MSX dataset that resolved to 2.50 Å (Figure S4). We first examined R324C, for which we obtained maps at 2.78 Å (apo), 2.45 Å (turnover), and 2.21 Å (ATP + MSX) resolution (Figures S5–S7).

**Figure 2.**
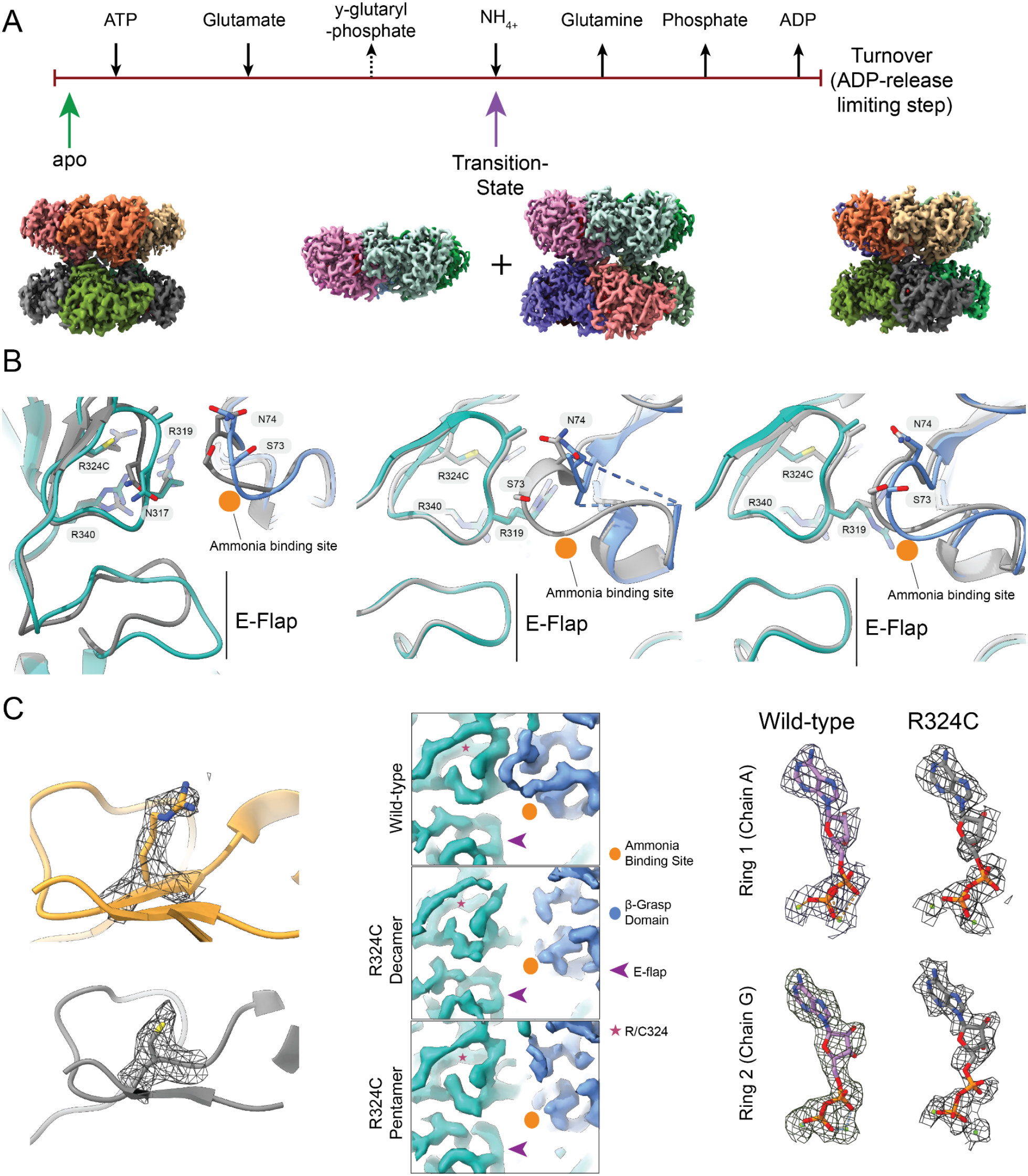
R324C destabilizes the active-site seam between monomers, disordering the β-grasp element adjacent to the ammonium-binding site. **A.** Reaction scheme showing the partially ordered substrate binding and product release proposed for ovine brain GS (Wedler, 1974) where black arrows indicate substrate and product binding/release and the dotted arrow corresponds to chemical conversion, with colored arrows indicating the reaction states captured by cryo-EM (middle), and global side views of the resulting sharpened maps (bottom). Maps are colored by chain and shown at a threshold corresponding to 80% atom inclusion. **B.** Active-site seam between monomers comparing wild-type (gray) with R324C (chain A, light sea green; chain B, cornflower blue) in the apo, transition-state-analog [ligand], and turnover conditions (left to right). Apo-R324C is compared with wild-type PDB 9OTQ and turnover-R324C with wild-type PDB 9OTO. **C.** Left: side-chain density for R324 (PDB 9OTQ) and C324, showing full side-chain density in the apo state for both. Middle: sharpened maps (each contoured at 80% atom inclusion) of wild-type, the R324C decamer, and the R324C pentamer at the active-site seam. Density for the β-grasp element [color] is present in wild-type but missing in R324C. Orange dot, ammonium-binding site; purple arrow, Glu-flap; magenta star, position 324. Right: ADP and Mg(II) density in wild-type (PDB 9OTO/EMD-70843) and R324C turnover maps. Both show clear density for these ligands, indicating that an ADP-bound state predominates under turnover for both. This is consistent with nucleotide release being rate-limiting. *Wedler (1974) proposed that ATP binds before NH₃ and glutamine is released before ADP. Glutamate binds randomly with respect to ATP, and Pi is released randomly with respect to ADP and glutamine. Exchanges involving nucleotides were the slowest, suggesting that nucleotide (ADP) release limits turnover.

R324C particles included a discernable pentameric population in addition to decamers (Figure 2A; Figure S6-S7), consistent with the minor pentameric species observed for this variant by size exclusion chromatography and mass photometry (Figure S3). Dissociation into pentamers was most pronounced in the ATP + MSX dataset, where there were sufficient particles of unique orientations to reconstruct a pentamer map (2.49 Å; Figure S7) but also yielded pentamer specific 2D classes in the R324C turnover dataset (Figure S6).

Within apo decameric particles, R324C closely resembled wild-type GS (PDB: 9OTQ/EMD-70845; Figure 2B and C) with the exception of a local structural alteration emanating from the mutation site through to the β-grasp domain of the adjacent monomer across the active site. Under turnover conditions, the active site contained clear density for ADP, which given the saturating substrate concentrations, indicates that R324C, like wild-type GS, accumulates in an ADP-bound state ahead of rate-limiting ADP release (Greene et al., 2026; Wedler, 1974), suggesting that the modest change in *k_cat_* did not alter rate-limiting step (Figure 1B). In wild-type GS, the R324 side chain forms a salt bridge with Glu338 in all three states and, when nucleotide is bound, also reaches the ADP β-phosphate. In R324C, the backbone hydrogen bonds between residues 324 and 338 were retained in all three states, but the cysteine side chain made neither interaction, and residue 324 had roughly a third as many close contacts as in wild-type.

The clearest difference from wild-type appeared in the transition-state complex. In wild-type GS bound to ATP and MSX, the β-grasp loop (residues 60–76) is well ordered and packs over the ammonia binding site (Figure 2B). In R324C, density for this loop too weak to model despite the higher resolution of the R324C map (2.21 Å vs. 2.50 Å for wild-type), and the loop shifted away from the ammonia binding site, leaving the site conformationally heterogeneous (Figure 2B and C). Part of the loop was disordered, so residues 70–74 were left unmodeled in the R324C ATP + MSX decamer (70–73 in the pentamer). Elsewhere, the R324C active site closely resembled wild-type, including the bound ADP and phosphorylated MSX (P3S) and neighboring residues such as R319. Residue 324 does not contact the disordered segment (70–74) directly, but in wild-type ATP + MSX its side chain reaches Asp76 at the end of the loop on the neighboring subunit (Figure 2B).

Disorder of the β-grasp loop specifically in the transition state, the state mimicking ammonia transit to active site prior to nucleophilic attack on the γ-glutamyl phosphate intermediate, provides a structural explanation for the selective 36-fold increase in *K_M,NH4+_* for R324C, while its largely wild-type-like glutamate and ATP sites are consistent with its near-wild-type *K_M,Glu_* and *K_M,ATP_* (Figure 1B). It is also consistent with the weaker stabilization of R324C by ATP and MSX in DSF (+10.2 °C vs. +19.6 °C for wild-type; Figure 1B). These data suggest that R324C impairs catalysis by destabilizing the closed, ammonia-competent conformation of the active site rather than by altering the glutamate or ATP binding sites directly.

### R341C disorders Helix8 and the E-flap in ground states but adopts a wild-type-like transition state

We next determined structures of R341C in the apo state (2.68 Å), under turnover conditions (2.21 Å), and in the ATP + MSX transition-state complex (2.18 Å) and compared them to wild-type GS under turnover conditions (2.49 Å; PDB: 9OTO; Greene et al., 2026) (Figure 3A; Figures S8–S10). In the apo and turnover maps, R341C showed a large-scale loss of density around Helix8 at the outer tip of each subunit compared to wild-type (Figure 3A). Because these maps were of comparable resolution and were processed identically, we attribute this loss to intrinsic conformational heterogeneity rather than to differences in particle alignment or reconstruction. The E-flap was also unresolved in apo R341C, whereas it is mostly resolved in apo wild-type GS (Greene et al., 2026). Per-residue map values and local resolution showed that the weakened density spans roughly residues 255–345 in both rings of the apo and turnover maps, covering Helix8, the E-flap and residues 320–330 next to residue 324 (Figures S11 and S12). In the R341C apo and turnover structures, residues that contact MSX-P in the wild-type and R341C transition-state complexes, including G249, R299, E305, T306 and R319, could not be modeled, whereas E134, E136, E196, E203 and H253 were resolved in all states. These findings demonstrate that a substantial amount of the glutamate binding pocket is structurally heterogeneous, likely leading to the higher *K_M,Glu_*.

**Figure 3.**
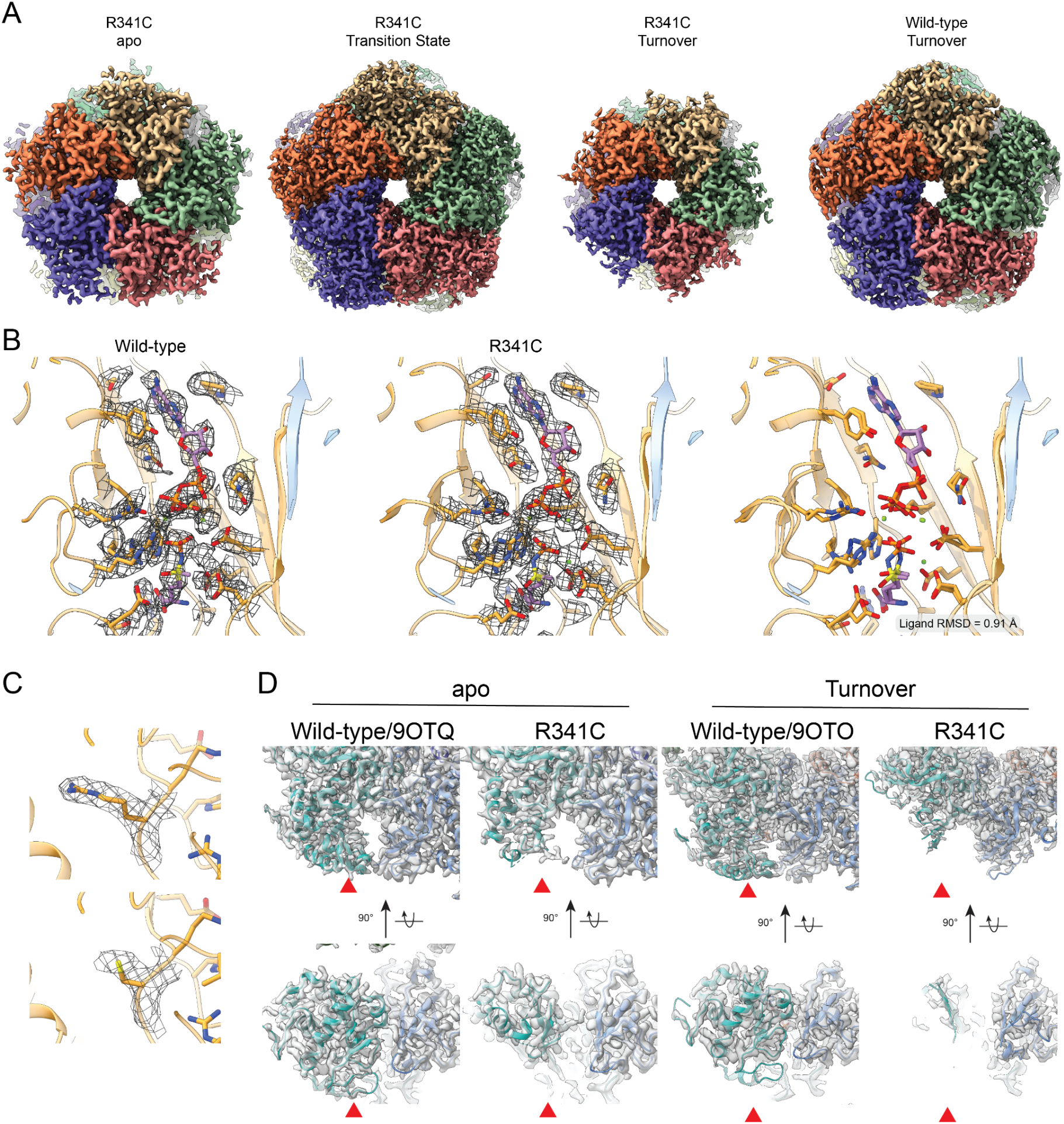
R341C disorders Helix 8 and the E-flap in ground states but adopts a wild-type transition state allowing normal *K_M,NH4+_*. **A.** Top views of sharpened cryo-EM maps of R341C in the apo state (2.68 Å), the ATP + MSX transition-state complex (2.18 Å) and under turnover conditions (2.21 Å), alongside wild-type GS under turnover conditions (2.49 Å; PDB 9OTO/EMD-70843; Greene et al., 2026). Maps are colored by chain, and each is shown at its own contour enclosing 80% of model atoms. Density at the outer tip of each subunit, around Helix 8, is lost in the R341C apo and turnover maps and restored in the transition-state complex. **B.** Active site of the wild-type (left) and R341C (middle) transition-state complexes, with map density (mesh) around ADP, phosphorylated MSX, Mg²⁺ ions (green) and surrounding residues of chain A. The superposition (right) shows the two active sites aligned, with a ligand RMSD of 0.91 Å. **C.** Density for residue 341 in the wild-type (top) and R341C (bottom) transition-state maps. The substituted cysteine is as well ordered as the wild-type arginine. **D.** Zoomed views of two adjacent subunits in the apo and turnover maps, from the top (upper row) and rotated 90° (lower row). Wild-type models (apo, PDB 9OTQ/EMD-70845; turnover, PDB 9OTO/EMD-70843) are shown in their own maps. Red arrowheads mark the Helix 8 region (top) or E-flap region (bottom) to show lost density in R341C maps.

Under turnover conditions, the R341C active site lacked interpretable density for nucleotide (Figure 3D), in contrast to wild-type GS and R324C, which both accumulate an ADP-bound state ahead of rate-limiting ADP release. This finding was unexpected because the ATP concentration on the grid (5 mM) far exceeded the *K_M,ATP_* of R341C, which is within 2-fold of wild-type. Glutamate (50 mM, the highest concentration compatible with vitreous ice) was near the *K_M,Glu_* of R341C (45 mM), so many active sites would be expected to lack glutamate at steady state. However, subsaturating glutamate alone predicts an ATP-bound rather than an empty active site. One possibility is that disorder of Helix8 and the E-flap in the R341C ground state weakens nucleotide binding. Because missing density cannot distinguish low occupancy from conformational heterogeneity, and because saturating glutamate was not attainable on the grid, we do not assign a rate-limiting step for R341C.

In contrast to the empty turnover active site, the R341C transition-state complex showed clear density for ADP and phosphorylated MSX and was otherwise essentially identical to wild-type. In the dominant transition-state class, Helix8 and the E-flap were fully ordered (Figure 3A), and the active site, including the bound ADP and phosphorylated MSX, superimposed closely on the wild-type transition-state model (Figure 3B). Moreover, the R341C transition-state complex was the only structure to resolve the C341 sidechain clearly. The R341C transition-state model superimposed on wild-type with a Cα RMSD of 0.32 Å over 371 pruned Cα pairs in ring 1 and 0.29 Å over 369 in ring 2; apart from the chain termini, no residue deviated by more than 1.6 Å (Figure S13). Thus, we stipulate that ligand binding to the active site provides sufficient thermodynamic binding energy to provide order to Helix8, the E-flap, and adjacent disordered regions.

These structures account for the kinetic and thermal behavior of R341C (Figure 1B). Helix8 and the E-flap form the glutamate side of the active site, so their disorder in the apo and turnover states should impose an energetic cost to organizing a glutamate-competent pocket, consistent with the 28-fold increase in *K_M,Glu_*. Once the transition state is reached, however, R341C adopts a wild-type conformation, consistent with its near-wild-type stabilization by ATP and MSX in DSF (+18.3 °C vs. +19.6 °C), despite a 5.7 °C lower apo melting temperature. The empty turnover active site suggests similarly, where nucleotide was retained only once the glutamate side of the active site was occupied and ordered, as in the irreversibly trapped ATP + MSX complex, suggesting that nucleotide binding and glutamate-site ordering are coupled in R341C. R341C therefore destabilizes the ground states that precede glutamate binding rather than the transition state itself, the opposite of R324C, whose defect emerged only in the transition state (Figure 2). These results partly support molecular dynamics predictions of Helix8 destabilization in R341C (Frieg et al., 2016), but the destabilization is confined to ground states, and *K_M,ATP_* is not increased, arguing against loss of ATP contacts as the cause.

## Discussion

Pathogenic variants of human GS were identified two decades ago (Johannes Häberle et al., 2005b), but how these single substitutions impair the enzyme had been examined only by molecular dynamics (Frieg et al., 2016). By combining steady-state kinetics, thermal stability measurements, and matched cryo-EM datasets that span the catalytic cycle, we find that the disease variants fold and assemble into stable enzymes whose primary defect is catalytic, and that each substitution acts by locally destabilizing a different, substrate-specific region of the active site at a different point in the reaction. R341C disorders Helix8 and the E-flap, which form the glutamate side of the active site, in the apo and turnover ground states but recovers a wild-type transition state, raising *K_M,Glu_* without lowering *k_cat_*. R324C instead leaves the ground states largely intact but disrupts the β-grasp loop over the ammonia site specifically in the transition state, raising *K_M,NH4+_* 36-fold. For R324S and R341H, which we did not examine structurally, the kinetics follow a similar pattern where R341H, like R341C, selectively raised *K_M,Glu_*, but, R324S not only raised *K_M,NH4+_*, but also was impaired for ATP and glutamate too and was barely stabilized by ATP and MSX, suggesting that serine at position 324 perturbs the active site more broadly than cysteine.

These mechanisms help explain the clinical presentation of GS deficiency, in which patients have hyperammonemia and low glutamine but normal glutamate due to low intrinsic enzyme activity (Johannes Häberle et al., 2005b; Spodenkiewicz et al., 2016). The variant with the earliest lethality, R324C, is the one whose defect falls on ammonia incorporation. Its *K_M,NH4+_* of ∼2 mM is far above normal circulating ammonia (typically below ∼50 µM) and above the levels reached in most hyperammonemic crises (Bosoi & Rose, 2009; Dasarathy et al., 2017), so R324C should clear little ammonia *in vivo* even though its *k_cat_* is only modestly reduced. The glutamate defects of the R341 variants, in contrast, may be partly buffered by the high intracellular glutamate of brain and liver (Albe et al., 1990; Dasarathy et al., 2017). Disease severity does not appear to map onto any single kinetic parameter, however, as R324S impairs all three substrates and lowers catalytic efficiency for glutamate 81-fold, yet it was associated with the longest survival (Spodenkiewicz et al., 2016), suggesting that cellular expression, turnover, and regulation of GS also shape the phenotype. GS levels are tightly controlled, including by glutamine-triggered degradation (Nguyen et al., 2016; Van Nguyen et al., 2017), CRBN recognition of a PCMT1-generated C-terminal degron (Zhao et al., 2026), and start-loss variants that stabilize GS also cause epileptic encephalopathy (Jones et al., 2024), so both too little and too much GS activity are pathogenic. Finally, dietary glutamine supplementation, which bypasses the enzyme, has shown partial benefit (Häberle et al., 2012), consistent with ammonia clearance depending directly on GS activity.

These variants display local structural disorder that alters enzyme activity. Thermal stability differed among the variants by only a few degrees and did not predict kinetic severity where R324C was as stable as wild-type in the apo state yet had the most severe ammonia defect, whereas R341C was destabilized by ∼6 °C yet retained full turnover. The kinetic phenotype instead tracked where, and at which step of the cycle, order was lost. This parallels mobile loops and lids in enzymes such as dihydrofolate reductase and adenylate kinase, where the populations of specific loop conformations at each step govern substrate binding and turnover (Boehr et al., 2006; Henzler-Wildman et al., 2007), and the broader view that loop dynamics are a major target of enzyme evolution (Corbella et al., 2023). In this framework, R341C raises the free energy of the glutamate-competent ground state, which increases *K_M_* without changing the transition state, while R324C selectively destabilizes the conformation needed for ammonia attack. These variants resemble disease variants in other enzymes, which leave the fold intact and instead change how rigid and flexible regions are distributed, at positions coupled to functional sites (Campitelli et al., 2025). Computational studies of disease-associated enzyme variants likewise trace activity loss to altered dynamics and catalytic steps (Dissanayake et al., 2025).

These conclusions depended on comparing well-matched cryo-EM datasets. Because GS is a large (∼420 kDa) and symmetric (C5 symmetry applied to each final reconstruction), every dataset reached 2.2–2.8 Å resolution with near identical processing, which allowed us to interpret missing density for Helix8, the E-flap, or the β-grasp loop as genuine conformational heterogeneity rather than a difference in map quality. Collecting each enzyme in the apo, turnover, and transition-state conditions further placed each defect along the reaction coordinate. Cryo-EM also resolved heterogeneity at the level of assembly, revealing the partial dissociation of R324C decamers that ensemble solution measurements would average away. However, missing density alone cannot distinguish disorder from partial occupancy or report on the rates of interconversion, and complementary measurements such as HDX-MS, NMR, or MD would help define these dynamics.

Enzymes rely on an ensemble of conformations to bind substrates, carry out chemistry, and release products, and the amino acid sequence encodes the energy landscape that governs these states. These GS disease variants show how finely this landscape is tuned: a single substitution can leave the fold and even the transition state intact, yet shift the balance of specific local conformations enough to cause fatal disease. As natural, partial loss-of-function perturbations, disease variants therefore remain useful probes of which conformational features an enzyme relies on, and in GS they reveal that the glutamate and ammonia sites are each controlled by their own locally ordered elements at distinct points in the catalytic cycle.

## Materials and Methods

### Mutagenesis and expression of GS variants

The R324C, R324S, R341C, R341H and R298A substitutions were introduced into wild-type human GS (GLUL) in a pET28a vector encoding an N-terminal His_8_-SUMO tag. The plasmid was amplified by PCR with mutagenic primers (IDT), and the product was phosphorylated, ligated and template-digested with KLD enzyme mix (NEB) before transformation into *E. coli* XL1-Blue. All constructs were confirmed by whole-plasmid sequencing (Quintara or Elim Biosciences).

Variant plasmids were transformed into *E. coli* BL21(DE3). Cultures (2 L Terrific Broth, RPI) were inoculated from overnight starters, grown at 37 °C to an OD600 of 0.6 to 1.0, and induced with 0.5 mM IPTG (GoldBio) for 3 h at 37 °C. Cells were harvested by centrifugation (3,500 × g, 15 min, 4 °C), resuspended in 25 mL of resuspension buffer (60 mM HEPES pH 7.6, 50 mM NaCl, 50 mM KCl, 10 mM MgCl_2_, 0.5 mM TCEP, 2 mg/mL chicken egg white lysozyme, cOmplete protease inhibitor (Roche) and 500 U Pierce™ Universal Nuclease for Cell Lysis) and stored at −80 °C.

### Purification of GS variants

Ni-NTA buffer A contained 50 mM HEPES pH 7.5, 350 mM NaCl, 50 mM KCl, 10 mM MgCl_2_, 25 mM imidazole and 0.5 mM TCEP. Buffer B was buffer A with 500 mM imidazole. Thawed cell suspensions were diluted in buffer A with lysozyme (2 mg/mL), cOmplete protease inhibitor and 500 U Pierce™ Universal Nuclease for Cell Lysis, and lysed by sonication (3 min total; 15 s pulses separated by 59 s rests). Lysates were clarified by centrifugation (10,000-20,000 × g, 30 min, 4 °C).

Clarified lysate was loaded onto a 1 mL Ni-NTA column on an ÄKTA Start system (Cytiva), washed with 25 mL of buffer A and eluted with 5 mL of buffer B. The His_8_-SUMO tag was removed by incubating the eluate with 200 µg of Ulp1 protease (Mossessova & Lima, 2000) while dialyzing against buffer A for at least 24 hours at 4 °C. The cleaved protein was then passed over a second 1 mL Ni-NTA column. Flow-through fractions containing tagless GS were analyzed by SDS-PAGE and then loaded onto a Superose 6 Increase GL size exclusion chromatography column (Cytiva) pre-equilibrated with buffer A with no imidazole. Size exclusion fractions corresponding to decameric GS by elution volume and more than 95% pure by Coomassie staining were pooled and kept at 4 °C for the initial activity screen. Glycerol was then added to 10% (v/v), and the protein was aliquoted, flash frozen in liquid nitrogen and stored at −80 °C. Protein concentrations throughout were determined from A_280_ on a NanoDrop spectrophotometer (Thermo Fisher Scientific) with an extinction coefficient calculated from the amino acid sequence (Pace et al. 1995). Initial expression, purification and activity screening of the variants were carried out by students in an undergraduate biochemistry laboratory course at San Francisco State University (CHEM 343).

### Initial activity screen

Each variant was first screened with the PK/LDH-coupled assay described below, at 0.1 mg/mL GS in 60 µL reactions containing 60 mM HEPES pH 7.6, 50 mM NaCl, 50 mM KCl, 10 mM MgCl_2_, 0.5 mM TCEP, 5 mM ATP, 7.5 mM PEP, 1 mM NADH (Roche), 3 U/mL PK (Sigma) and 3 U/mL LDH (Sigma-Aldrich). *L*-Glutamate or NH_4_Cl (Sigma) was titrated from 50 to 0.02 mM with the other held at 50 mM. A_340_ was read for 10 min at room temperature in black, clear-bottom, half-area 96-well plates (Corning) on a SpectraMax 190 (Molecular Devices). Initial rates were obtained by linear fits in SoftMax Pro and fit to the Michaelis-Menten equation in Prism (GraphPad) (Figure S6). These screening data were used to select conditions; none of the parameters reported in Fig. 1B comes directly from class data.

### Steady-state kinetics

ATP hydrolysis was measured with an NADH-coupled assay using pyruvate kinase (PK) and lactate dehydrogenase (LDH) (Sigma), following the protocol of Greene et al., 2026. GS was mixed with ATPase mix containing 60 mM HEPES pH 7.6, 50 mM NaCl, 50 mM KCl, 10 mM MgCl_2_, 0.5 mM TCEP, 1 mM NADH, 7.5 mM phosphoenolpyruvate and 6 U/mL each of PK and LDH, at 0.05 mg/mL GS in 20 µL reactions in 384-well clear-bottom plates (Corning). NADH depletion was followed by the decrease in A_340_ at 25 °C on a Synergy Neo2 plate reader (Agilent BioTek). One substrate was titrated at a time in a twelve-point, twofold dilution series, with the others held at saturating concentrations. Absorbance was converted to NADH concentration with an NADH standard curve measured in the same plate type and volume. All variants were assayed at 0.05 mg/mL because wild-type GS activity does not differ between 0.01 and 0.1 mg/mL (Greene et al., 2026), and lower concentrations could favor dissociation of variants into less active oligomers.

Initial rates were taken from linear fits to the raw A_340_ traces over the linear phase of each reaction, after the temperature-equilibration lag and before NADH depletion. Rates were normalized to the GS monomer concentration (M_r_ 42,000), plotted against substrate concentration and fit to the Michaelis-Menten equation (Eq. 1) by nonlinear least squares in lmfit (Newville et al. 2014 10.5281/zenodo.598352). Fits with an added constant baseline term were compared by AICc (Hurvich & Tsai, 1989). For R341C, three glutamate dilution series from the same plate were pooled.

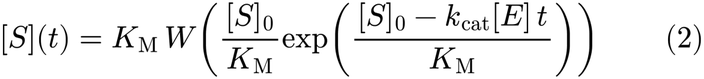

At low NH_4_Cl, ammonium was consumed before a steady state was reached. Wells in which ammonium was substoichiometric to NADH were therefore analyzed as full progress curves (Duggleby, 1995), following the plate_reader package (Jacobs 2024 - https://github.com/rowanjacobs/plate_reader). Remaining ammonium was calculated from the NADH yet to be oxidized, after subtracting the slow ammonium-independent background rate, and fit to the integrated Michaelis-Menten equation (Eq. 2; Schnell & Mendoza, 1997):

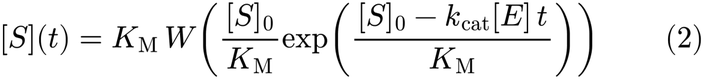

where W is the Lambert W function, [S]_0_ is the ammonium concentration at the first analyzed read and [E] is the GS monomer concentration. Because [S]_0_ was below *K_M_* in most wells, *k_cat_* and *K_M_* could not be resolved independently, and *k_cat_*/*K_M_* was obtained from the first-order limit of Eq. 2:

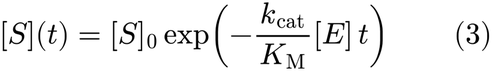

Parameters are reported as best-fit value ± standard error of the fit or, for progress curves, as mean ± SD of per-well *k_cat_*/*K_M_* values. Analysis scripts are available on Zenodo (https://doi.org/10.5281/zenodo.24910388).

### Differential scanning fluorimetry

Thermal stability of wild-type GS and the R324C, R324S, R341C, R341H and R298A variants was measured by differential scanning fluorimetry (Niesen et al., 2007). Reactions (20 µL) contained 5 µM GS (monomer), 5× SYPRO Orange (Thermo Fisher Scientific) and 60 mM HEPES pH 7.6, 50 mM NaCl, 50 mM KCl, 10 mM MgCl_2_, 0.5 mM TCEP, with one of four ligand conditions: apo; 5 mM ATP; 5 mM ATP and 50 mM *L*-glutamate; or 5 mM ATP and 50 mM *L*-methionine-S-sulfoximine (MSX). Samples were dispensed from master mixes into white 96-well PCR plates (NEST), sealed with optically clear film (Axygen), centrifuged (1,000 × g, 1 min) and heated from 25 to 95 °C at 1 °C/min in a qTOWER³ G (Analytik Jena) while fluorescence was recorded in the TAMRA channel (excitation 535 nm, emission 580 nm). Apparent melting temperatures (T_m_,app) were obtained by fitting a Boltzmann sigmoid in Prism (GraphPad). Each condition was measured in technical triplicate.

### Cryo-EM sample preparation

Frozen GS aliquots were thawed and purified by size-exclusion chromatography on a Superose 6 Increase 10/300 GL column (Cytiva) in 60 mM HEPES pH 7.6, 50 mM NaCl, 50 mM KCl, 10 mM MgCl_2_, 0.5 mM TCEP. Fractions corresponding to the decamer (elution volume about 16 mL) were pooled, quantified by A_280_ and tested for activity. Quantifoil R1.2/1.3 grids with a 2 nm continuous carbon film were glow discharged in a PELCO easiGlow (15 mA, 10 s glow, 15 s hold). GS (0.3 mg/mL final) was prepared apo (buffer added) or under turnover (5 mM ATP, 25 mM NH_4_Cl and 50 mM *L*-glutamate). Turnover reactions were started at room temperature and vitrified 53 to 59 s later, within the steady-state phase. Samples (3 µL) were applied to grids in a Vitrobot Mark IV (Thermo Fisher Scientific) at 18 °C and 100% humidity, allowed to adsorb for 30 s, blotted for 11 s at blot force 3 (Whatman No. 1) and plunged into liquid ethane.

### Cryo-EM data collection

Data were collected with EPU (Thermo Fisher Scientific) on a Titan Krios G3i operated at 300 kV at the Stanford-SLAC Cryo-EM Center (S2C2), equipped with a BioQuantum energy filter (20 eV slit) and a K3 direct electron detector (Gatan). Movies were recorded at 0° stage tilt and a nominal magnification of 106,000× (0.86 Å physical pixel), with a total dose of 35 e⁻/Å² fractionated over 125 frames or 40 e⁻/Å² fractionated over 72 frames (Table S1) and a nominal defocus of −0.8 to −2.0 µm. The zero-loss peak was centered and a gain reference collected before each session. Fringe-free illumination and image shift were used to record multiple images per hole, with beam tilt compensated for coma-free alignment.

### Cryo-EM image processing

Movies were motion corrected and CTF parameters estimated with the patch-based jobs in cryoSPARC 4.4.1 - 5.0.7 (Punjani et al., 2017), and micrographs with CTF fits worse than 5 Å were discarded. Particles were blob picked (90 to 120 Å diameter), extracted in 256-pixel boxes and cleaned by 2D classification. With a wild-type GS map as the initial reference, particles were refined by homogeneous refinement followed by non-uniform refinement (Punjani et al., 2020) with C5 symmetry. Final maps reached 2.50 Å (wild-type, ATP + MSX), 2.78 Å (R324C apo), 2.45 Å (R324C turnover), 2.21 Å (R324C ATP + MSX decamer), 2.49 Å (R324C ATP + MSX pentamer), 2.68 Å (R341C apo), 2.21 Å (R341C turnover) and 2.18 Å (R341C ATP + MSX) by the gold-standard FSC = 0.143 criterion. Movie, micrograph and particle counts for each dataset are in Table S1 and Figures S4 and S10.

### Model building and refinement

The wild-type human GS model (PDB 9OTO) was mutated to each variant sequence and rigid-body fit into each map in UCSF ChimeraX 1.7 - 1.12 (Meng et al., 2023). Models were built iteratively in ISOLDE 1.7 (Croll, 2018), Coot 0.9.8.8 (Emsley et al., 2010) and Phenix 1.21 - 2.12, including real-space refinement and comprehensive cryo-EM validation (Afonine et al., 2018; Liebschner et al., 2019). Model statistics are in Table S1. For per-residue local resolution and map values (Figures S11 and S12), each wild-type ATP + MSX subunit was superposed locally onto the corresponding subunit of each structure in ring 1 and ring 2, and map values at its atom positions were divided by the contour level enclosing 80% of that structure’s own model atoms.

## Author Contributions

**Emilio Mejia:** Investigation (lead); formal analysis (lead); validation (equal); visualization (lead); data curation (lead). **Markus C. B. Tecson:** Investigation (lead); formal analysis (lead); validation (equal); visualization (lead); data curation (lead). **Katherine Martinez:** Investigation (supporting); formal analysis (supporting); writing – original draft (supporting). **Regina Leyva Roman:** Investigation (supporting); formal analysis (supporting). **Nathaniel Bazan:** Investigation (supporting); formal analysis (supporting). **Lucky Gurung:** Formal analysis (supporting); data curation (supporting). **Hiroki Yamamura:** Investigation (supporting); formal analysis (supporting). **Amie Trinh:** Investigation (supporting); formal analysis (supporting). **Anushree Bhattacharya:** Investigation (supporting); formal analysis (supporting). **Ryan Leung:** Investigation (supporting); formal analysis (supporting). **Rowan Jacobs:** Software (lead). **Angel Arada:** Investigation (supporting); formal analysis (supporting). **Andrew A. Bautista:** Investigation (supporting); formal analysis (supporting). **Rawan J. Bakhit:** Investigation (supporting); formal analysis (supporting). **Tymesha N. Bovell:** Investigation (supporting); formal analysis (supporting). **Nicole Y. Gutierrez:** Investigation (supporting); formal analysis (supporting). **Sara A. Money:** Investigation (supporting); formal analysis (supporting). **Jeremy Nguyen:** Investigation (supporting); formal analysis (supporting). **Vanessa Robles:** Investigation (supporting); formal analysis (supporting). **Katrina C. Rosello-Duenas:** Investigation (supporting); formal analysis (supporting). **Adrial K. H. To:** Investigation (supporting); formal analysis (supporting). **Ever S. Vasquez-Portillo:** Investigation (supporting); formal analysis (supporting). **Heyam W. Zaghoul:** Investigation (supporting); formal analysis (supporting). **Erin Thompson:** Conceptualization (supporting). **Emma C. Carroll:** Conceptualization (supporting); methodology (supporting); investigation (supporting); formal analysis (supporting); validation (supporting); data curation (supporting); supervision (supporting); funding acquisition (supporting); writing – original draft (supporting); writing – review and editing (equal). **Eric R. Greene:** Conceptualization (lead); methodology (lead); investigation (supporting); formal analysis (supporting); validation (equal); data curation (supporting); supervision (lead); project administration (lead); funding acquisition (lead); writing – original draft (lead); writing – review and editing (lead).

## Acknowledgements

This work was supported by National Science Foundation Award No. 2428204 and a San Francisco State University Office of Research and Sponsored Programs Small Grant (SG101-3560-69100062) to E.R.G., and by the National Institute of General Medical Sciences of the National Institutes of Health under award number R16GM159690 to E.C.C. A.B. was supported by a Howell-CSUBIOTECH Research Scholar Award from the California State University Program for Education and Research in Biotechnology (CSUBIOTECH) and the Doris A. Howell Foundation for Women’s Health Research. R.L.R. was supported by the California State University STEM Pathways and Research Alliance (CSU-SPaRA), funded by the CSU Office of the Chancellor. M.C.B.T. and L.G. were supported by the Genentech Foundation Scholars Program (FR-015977-P13419). M.C.B.T. was also supported by the NIH Bridges to the Doctorate Program (T32GM142515), the NIH Undergraduate Research Training Initiative for Student Enhancement (U-RISE; T34GM145400), and the NSF Louis Stokes Alliances for Minority Participation (LSAMP) program (HRD-1826490). All grid freezing and cryo-EM data collection was performed at the Stanford-SLAC Cryo-EM Center (S2C2), which is supported by the National Institute of General Medical Sciences under grant 1R24GM154186 and was previously supported by the NIH Common Fund Transformative High-Resolution Cryo-Electron Microscopy program (U24GM129541).

## Data Availability Statement

Cryo-EM maps and atomic models have been deposited in the Electron Microscopy Data Bank (EMDB) and the Protein Data Bank (PDB) under the following accession codes: wild-type GS with ATP + MSX, EMD-90477 and PDB 40TY; R324C apo, EMD-90473 and PDB 40TU; R324C turnover, EMD-90474 and PDB 40TV; R324C ATP + MSX decamer, EMD-90475 and PDB 40TW; R324C ATP + MSX pentamer, EMD-90476 and PDB 40TX; R341C apo, EMD-90480 and PDB 40UB; R341C turnover, EMD-90479 and PDB 40UA; and R341C ATP + MSX, EMD-90478 and PDB 40TZ (Table S1). All entries were deposited for immediate release. Wild-type GS structures used for comparison were reported previously (PDB 9OTO and 9OTQ; Greene et al., 2026). Steady-state kinetics, differential scanning fluorimetry, size-exclusion chromatography and mass photometry data are available from the corresponding author upon reasonable request. Analysis code for the DSF fitting, steady-state kinetics and progress-curve fitting, and structural analysis is publicly available on Zenodo (https://doi.org/10.5281/zenodo.24910388).

