## Supplemental Materials for "Local Destabilization Yields Substrate-Specific Alterations in Disease Variants of Human Glutamine Synthetase"

### Supplementary Information

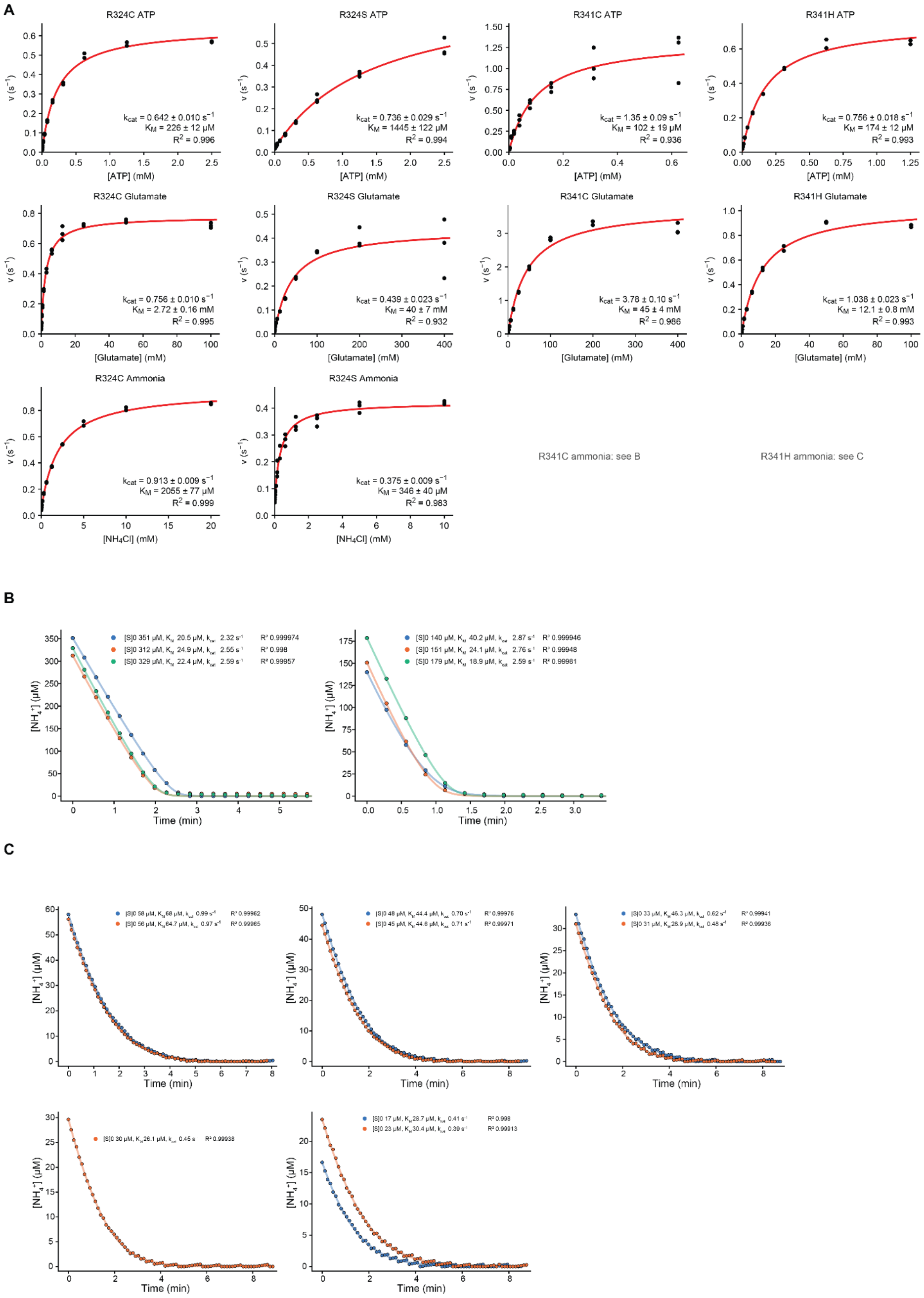


**Figure S1.** Steady-state kinetic fits for wild-type GS and each variant from ATP, glutamate, and ammonia titrations.

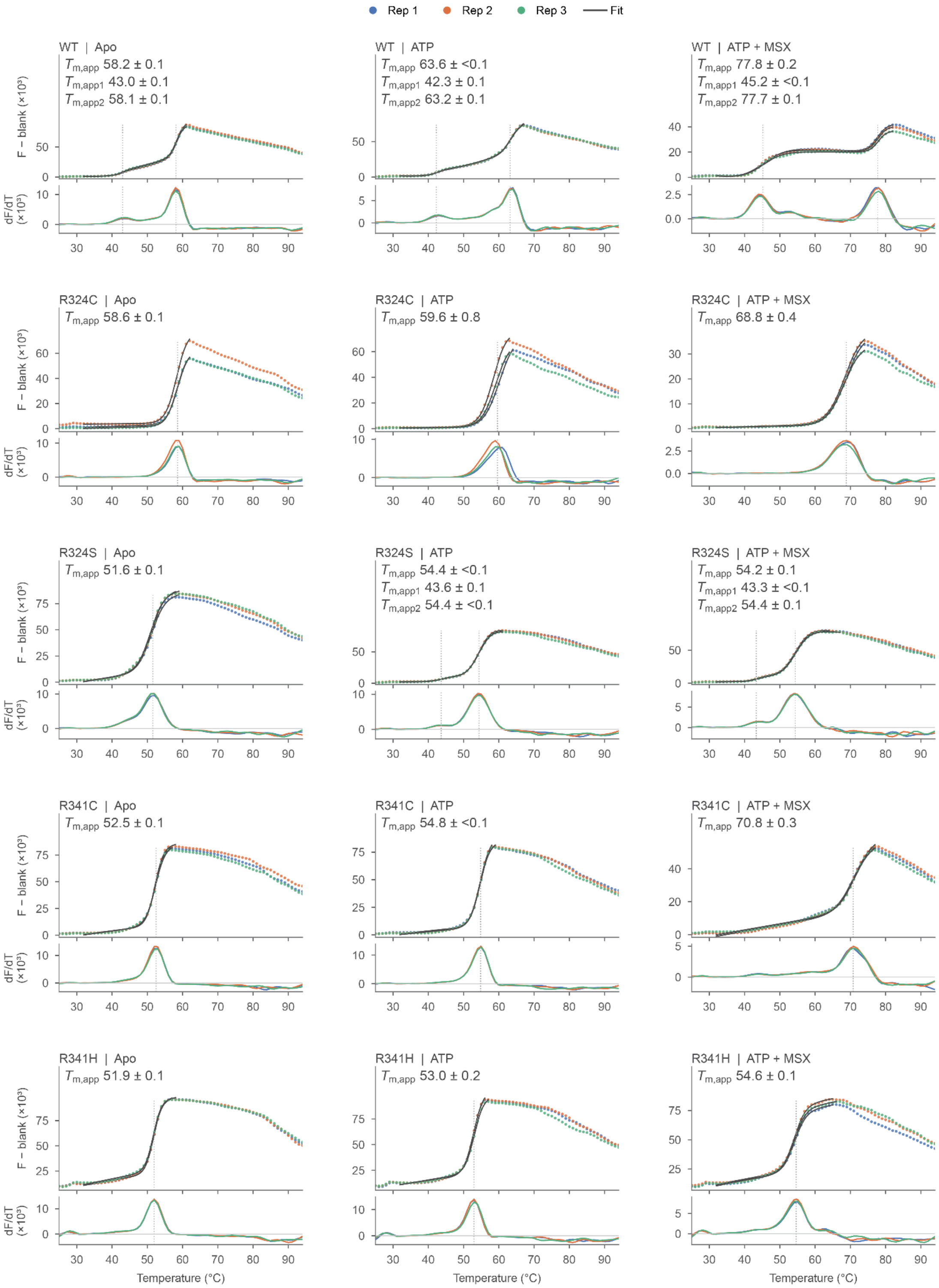


**Figure S2.** Differential scanning fluorimetry melt curves and first-derivative fits for wild-type GS and each variant in the apo, ATP, and ATP + MSX conditions.

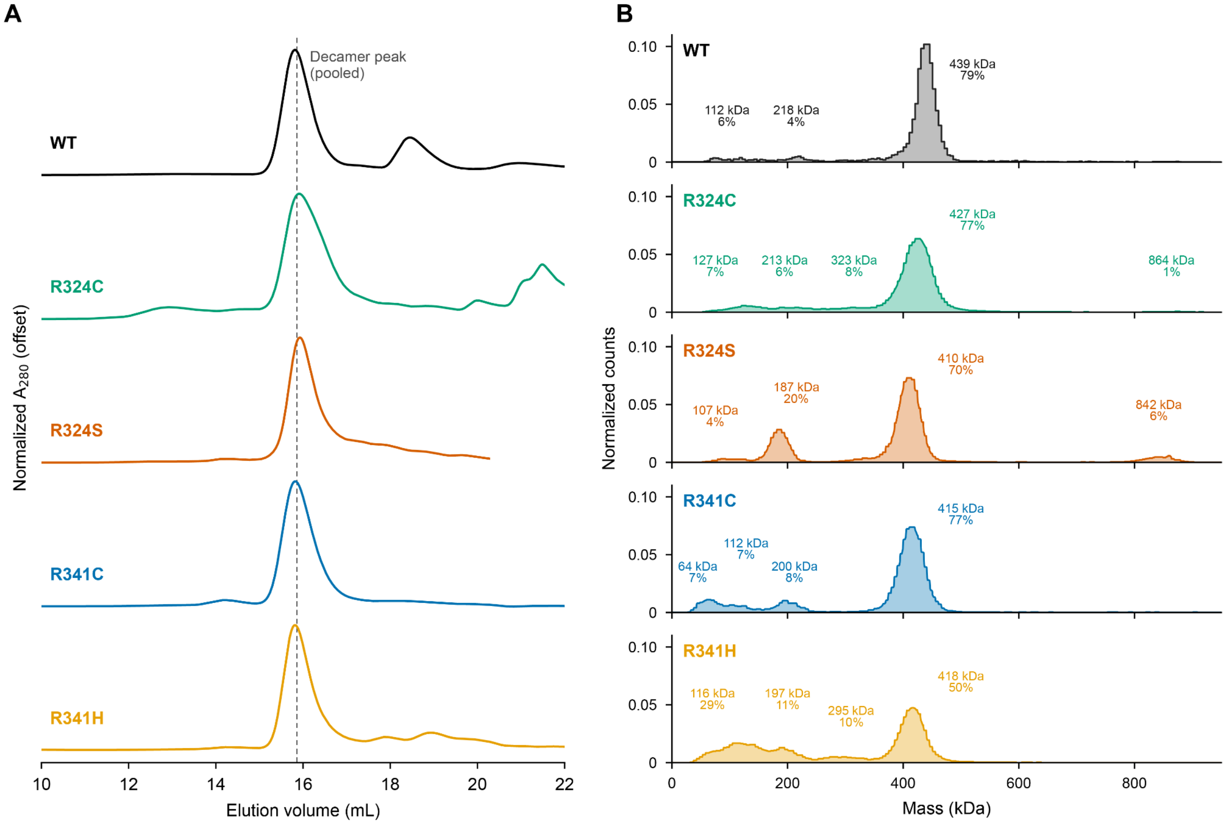


**Figure S3. Oligomeric state of purified GS variants.** (A) Superose 6 size-exclusion chromatograms of WT and variant GS, normalized to peak height and offset for clarity. All constructs elute as a single major peak at 15.8 to 15.9 mL (dashed line); only this decameric peak was pooled for downstream experiments. (B) Mass photometry of pooled protein at 0.01 mg/mL in base buffer (apo). Labels give the fitted mass and percentage of counts for each species. The dominant species for every construct (410 to 439 kDa) matches the GS decamer. WT values were fit separately from the variant data.

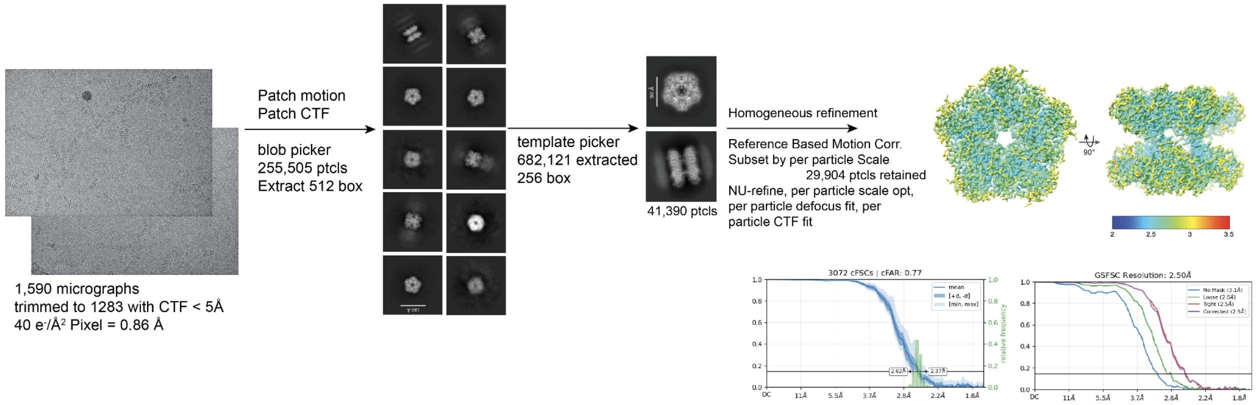


**Figure S4.** Cryo-EM processing workflow and validation for wild-type GS, ATP + MSX.

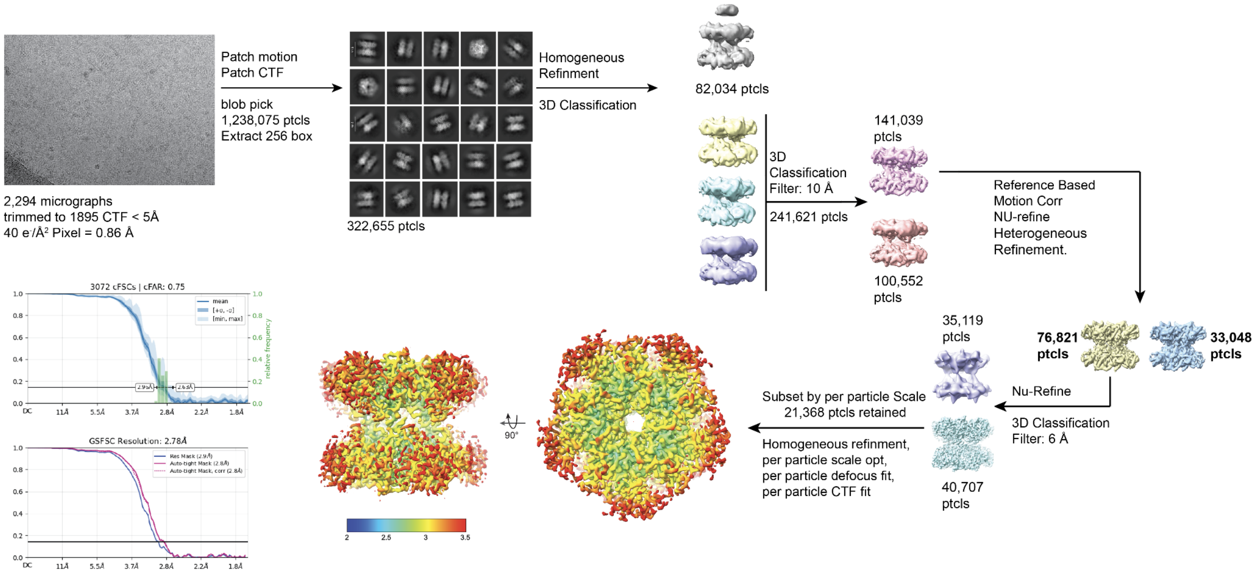


**Figure S5.** Cryo-EM processing workflow and validation for R324C, apo.

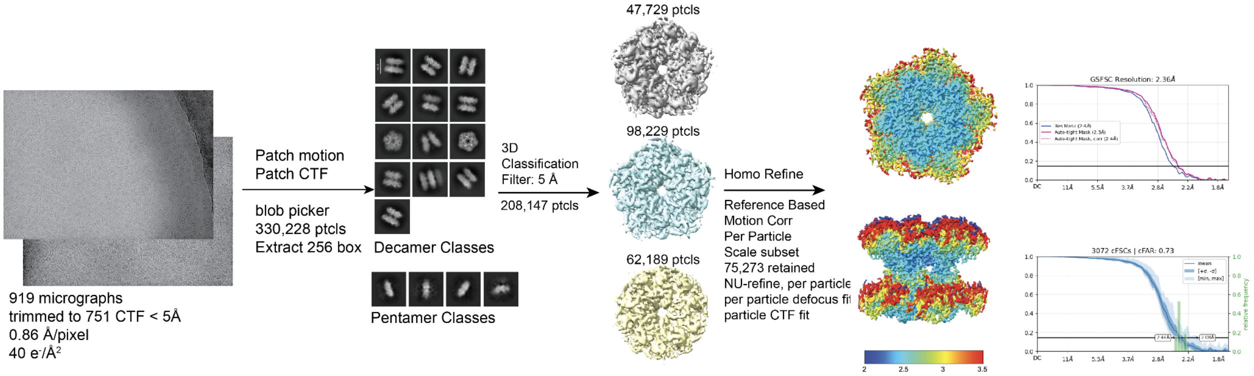


**Figure S6.** Cryo-EM processing workflow and validation for R324C, turnover.

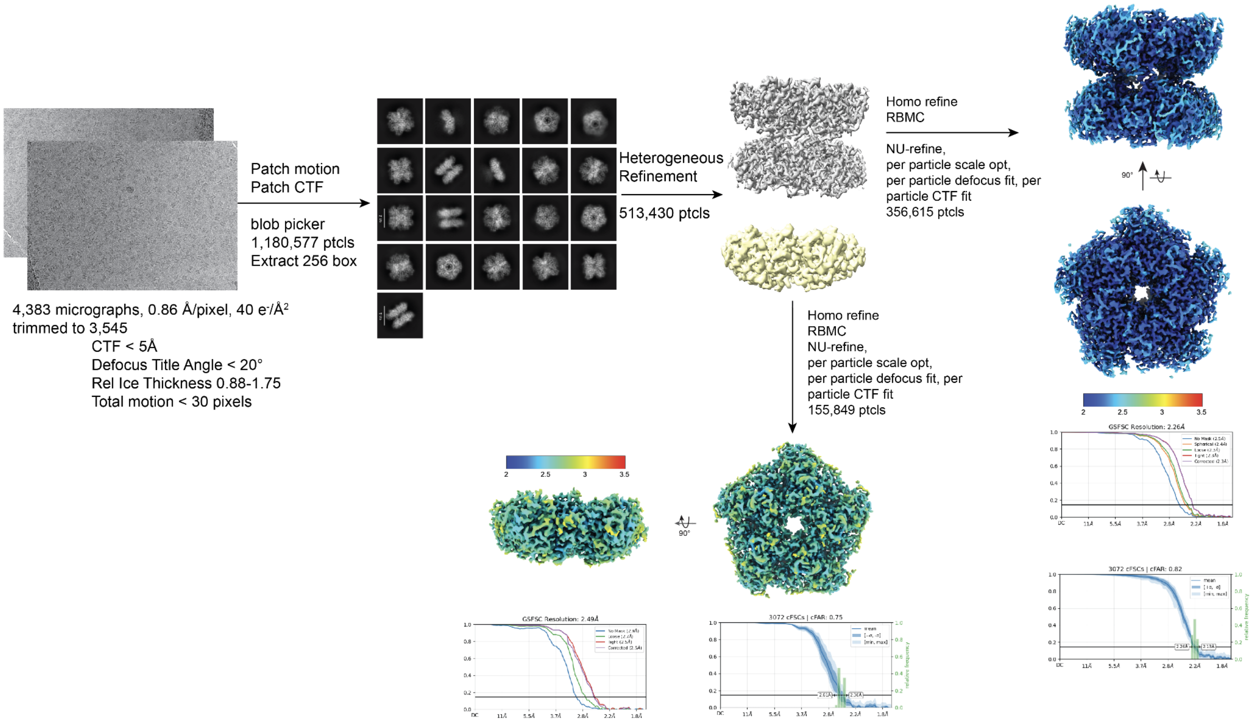


**Figure S7.** Cryo-EM processing workflow and validation for R324C, ATP + MSX, including pentamer/decamer classification.

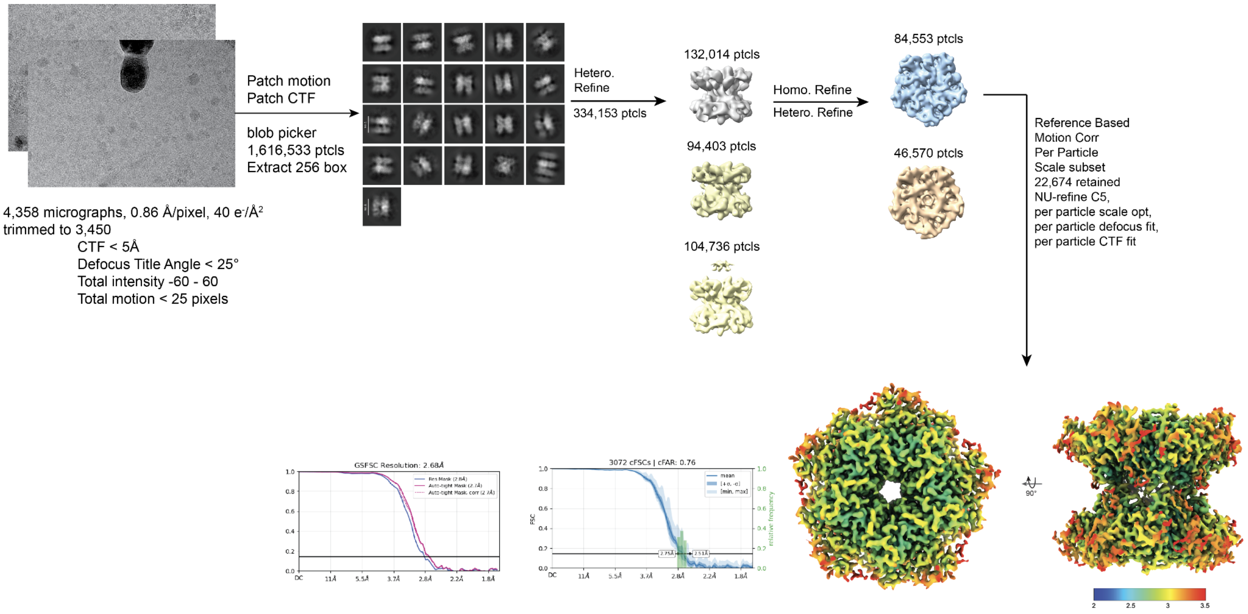


**Figure S8.** Cryo-EM processing workflow and validation for R341C, apo.

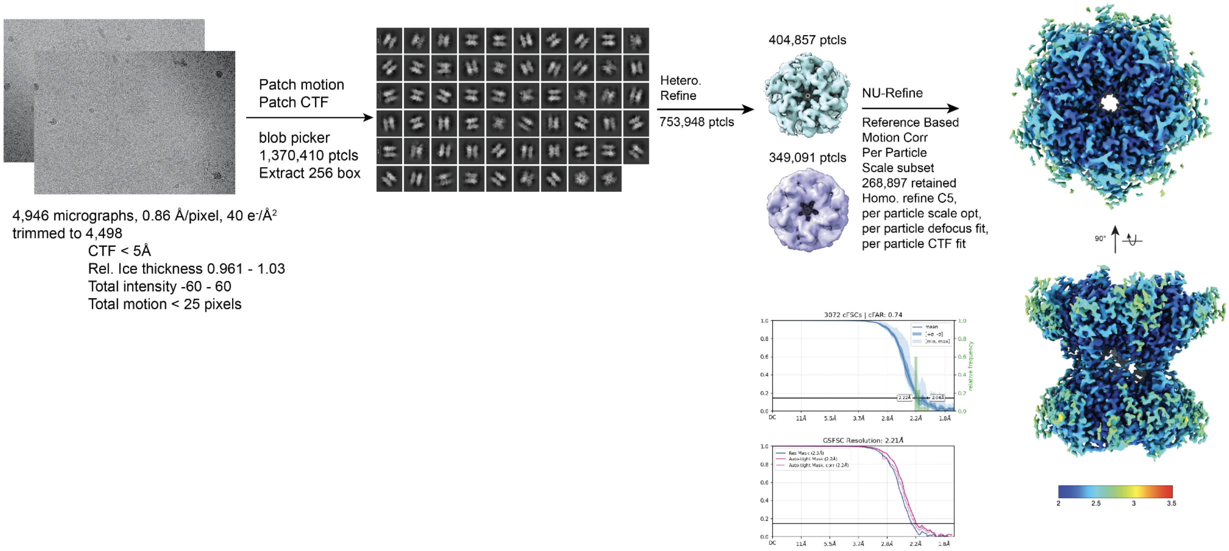


**Figure S9.** Cryo-EM processing workflow and validation for R341C, turnover.

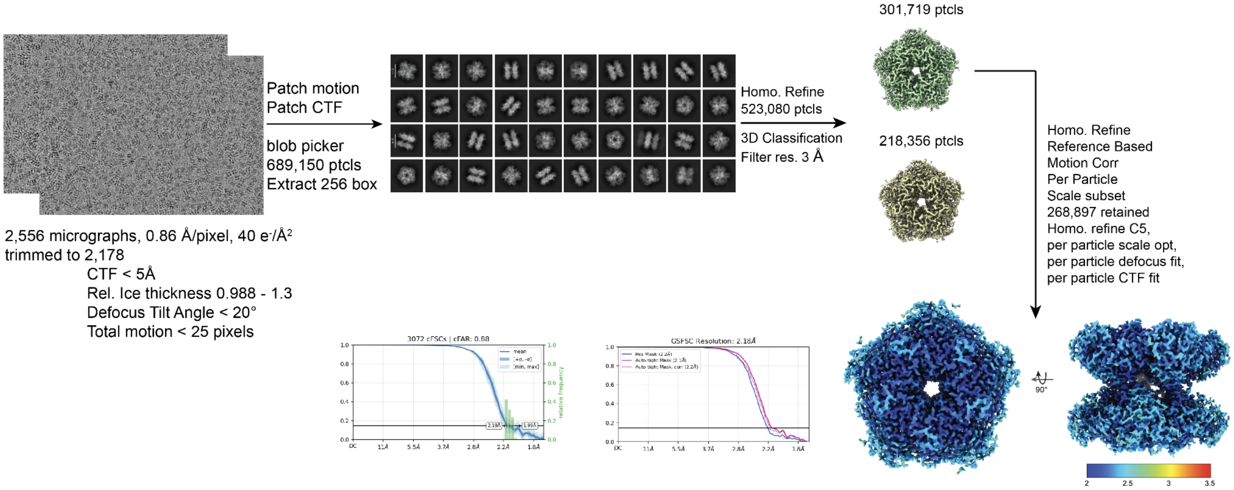


**Figure S10.** Cryo-EM processing workflow and validation for R341C, ATP + MSX, including transition-state classes.

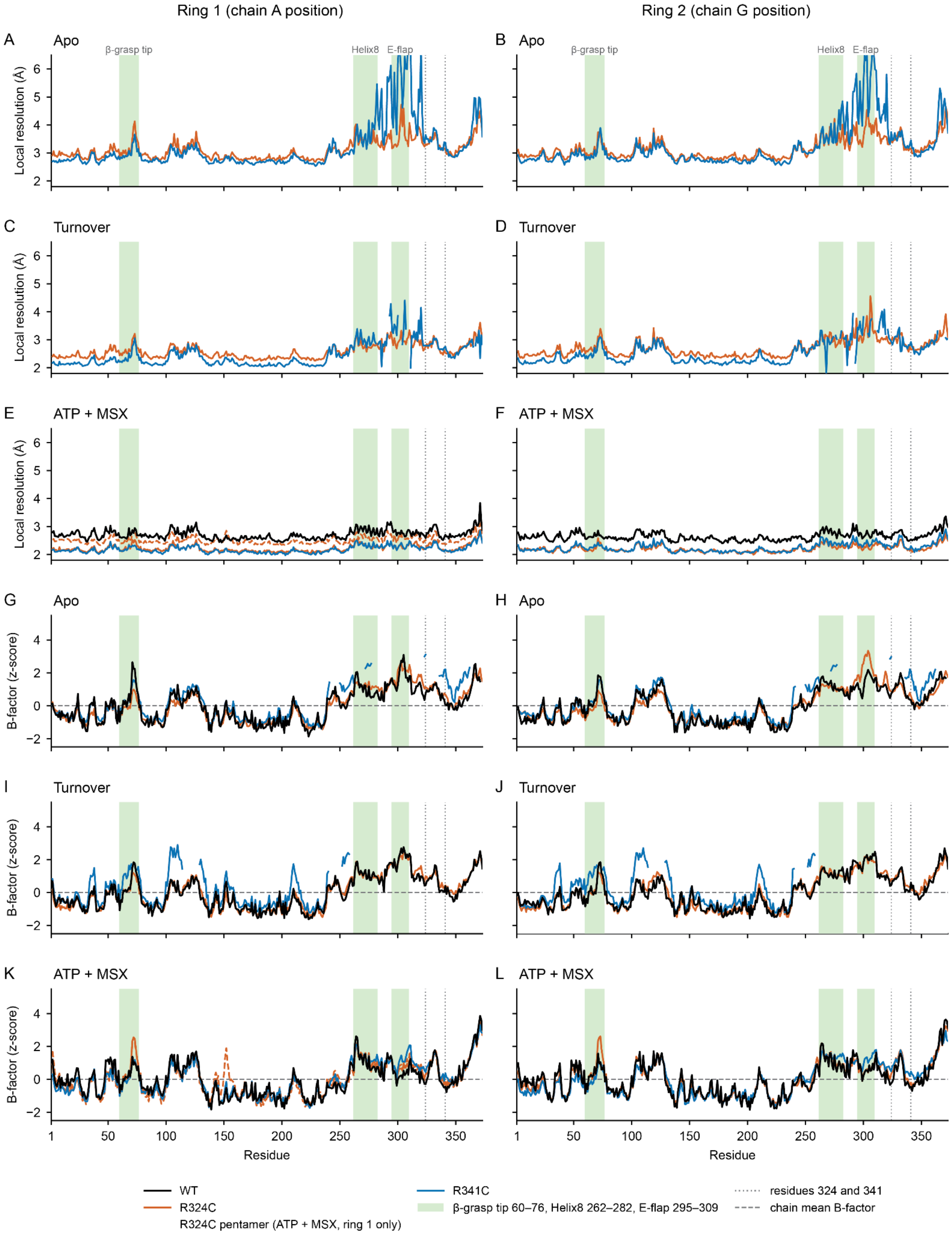


**Figure S11. Local resolution and B-factors along the GS chain.** (A–F) Per-residue local resolution in the apo (A, B), turnover (C, D) and ATP + MSX (E, F) states. (G–L) Per-residue model B-factors, as z-scores within each chain, for the same states. Left columns show the subunit in ring 1 and right columns the subunit in ring 2. Local resolution was read from cryoSPARC local resolution maps at the atom positions of the wild-type ATP + MSX model, after superposing it onto each structure's own subunit in that ring, and averaged per residue. Green bands mark the β-grasp loop (residues 60–76), Helix8 (262–282) and the E-flap (295–309). Dotted lines mark residues 324 and 341. The R324C ATP + MSX pentamer has one ring and appears in the left column only.

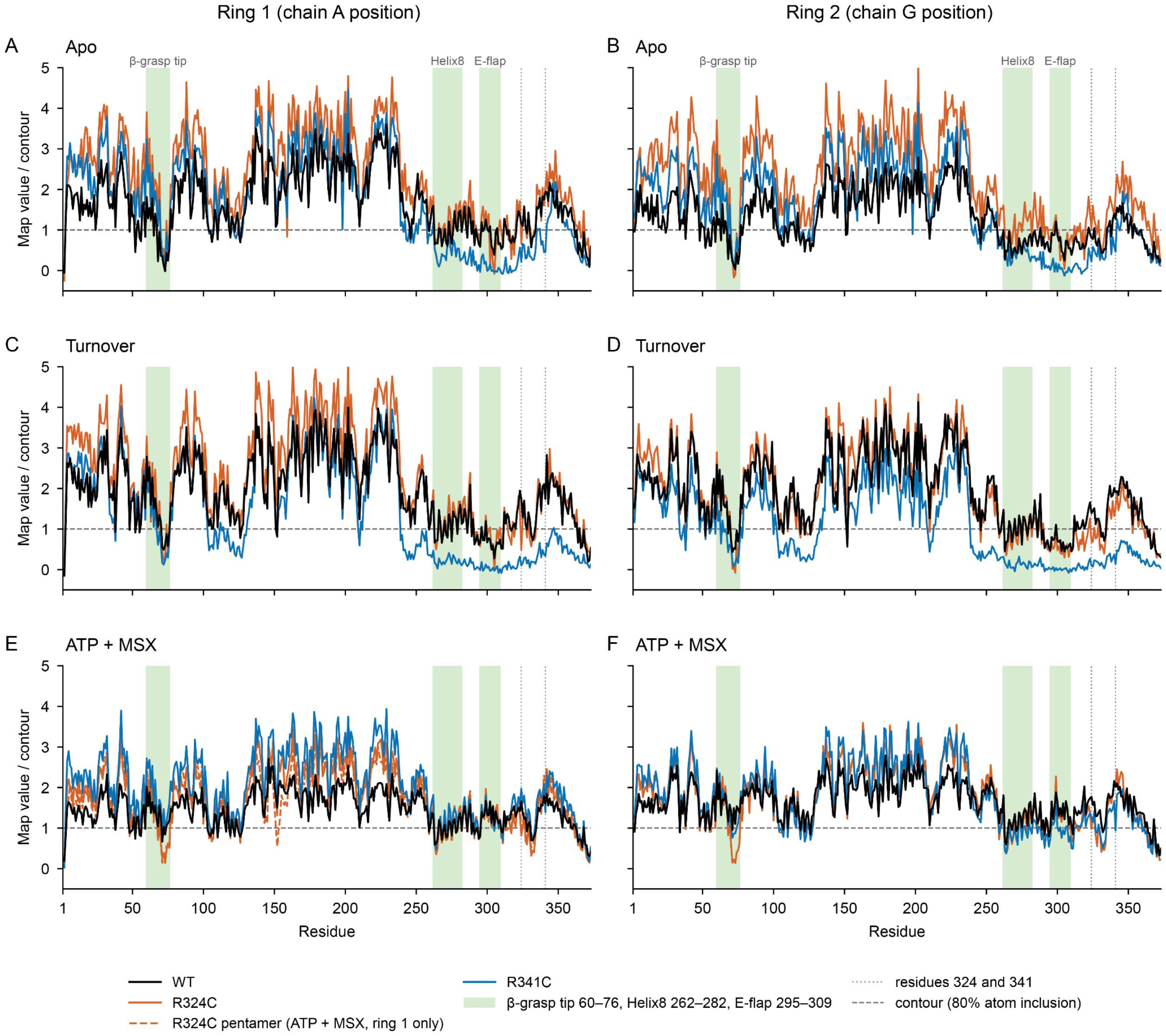



**Figure S12. Map density along the GS chain at matched contour.** Per-residue map values in the apo (A, B), turnover (C, D) and ATP + MSX (E, F) states, for the subunit in ring 1 (left) and ring 2 (right). Each sharpened map was read at the atom positions of the wild-type ATP + MSX model, after superposing it onto that structure's own subunit in each ring, so residues missing from a variant model are still sampled. Values were averaged per residue and divided by each map's contour level, defined as the level enclosing 80% of its own model's atoms. A value of 1 (dashed line) is at contour. Wild-type references are the apo filament (PDB 9OTQ), the turnover decamer (PDB 9OTO) and the ATP + MSX decamer from this study. Green bands and dotted lines are as in Figure S11.

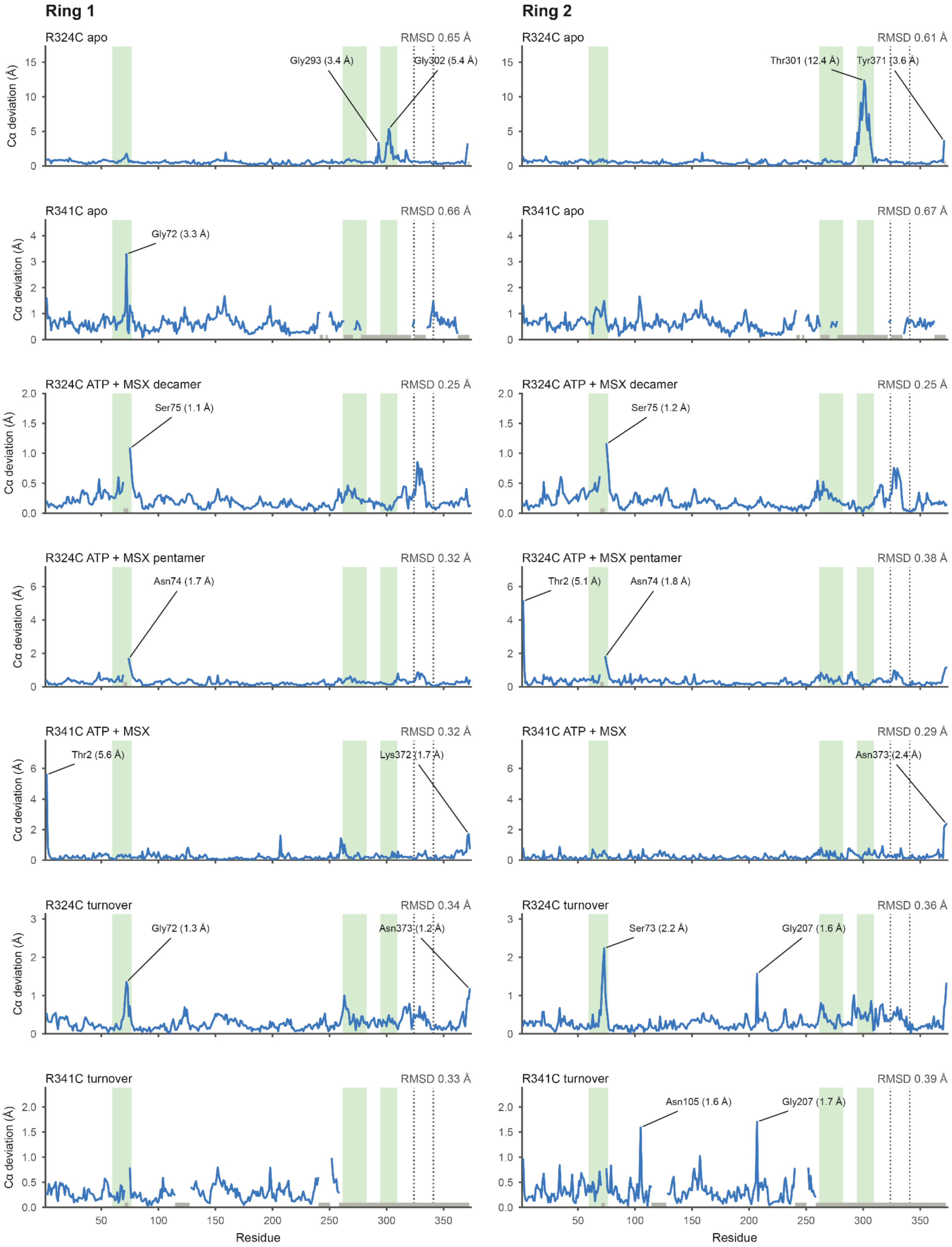


**Figure S13. Per-residue Cα deviation of each variant from wild-type in the matching**

**ligand state.** Apo variants are compared with the wild-type apo filament (PDB 9OTQ), ATP + MSX variants (the R324C decamer and pentamer, and R341C) with wild-type ATP + MSX (this study), and turnover variants with wild-type turnover (PDB 9OTO). Left and right columns show the subunit in ring 1 and ring 2 of the decamer. The R324C ATP + MSX pentamer has one ring, so its single subunit is compared with both wild-type rings. Each variant chain was superposed on its wild-type partner by Cα atoms with iterative pruning at 2.0 Å, and the Cα–Cα distance after superposition is plotted. The Cα RMSD over the pruned pairs is given at the upper right of each panel, and the two largest peaks in each panel are labeled with residue and deviation. Green bands mark the β-grasp loop (residues 60–76), Helix8 (262–282) and the E-flap (295–309). Dotted lines mark residues 324 and 341, and gray bars along the x-axis mark residues not modeled in one or both chains. No scale correction was applied for the pixel-size difference between 9OTQ (0.843 Å/pixel) and the variant maps (0.860 Å/pixel), which raises the apo baselines by about 0.2–0.3 Å without creating peaks.

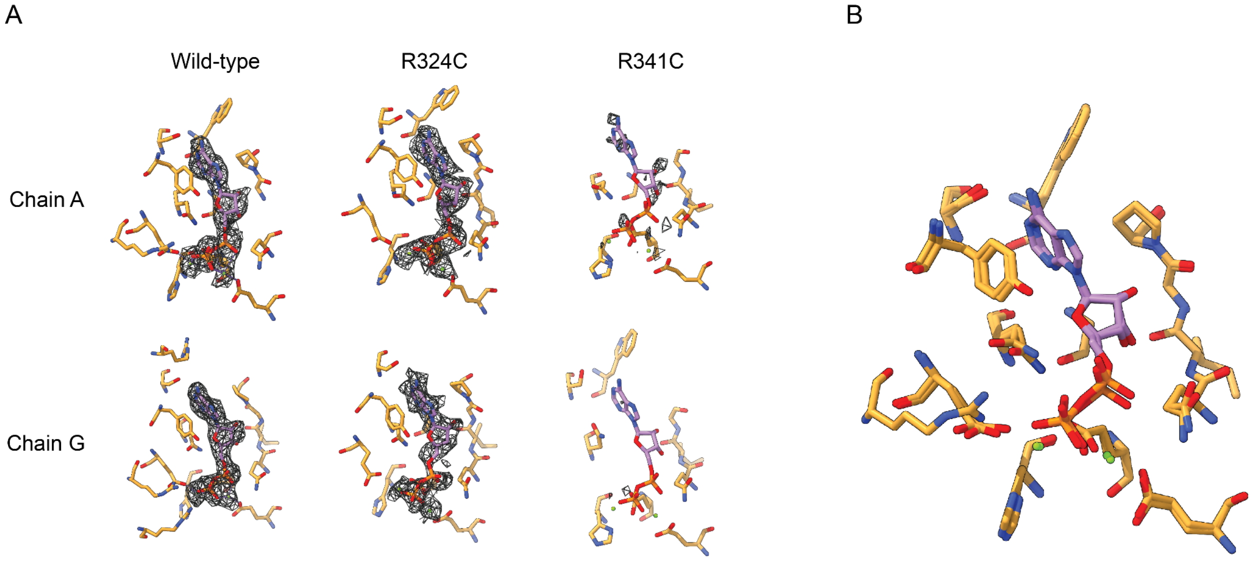



**Figure S14. Nucleotide occupancy of the active site under turnover conditions.** (A) Active sites of chain A (top) and chain G (bottom), which lie in opposite rings of the decamer, for wild-type GS (PDB 9OTO; EMD-70843), R324C and R341C under turnover conditions. ADP (purple), $Mg^{2+}$ ions (green) and protein residues within 4 Å of the ligands are shown, with atoms colored by heteroatom. Each sharpened map is shown as gray mesh within 2 Å of the ligands, contoured at the level enclosing 80% of its own model's atoms. The wild-type and R324C maps show continuous density for ADP and both $Mg^{2+}$ ions in both rings, whereas the R341C map has no density at the ligand positions in either ring. The ADP and $Mg^{2+}$ ions in the R341C panels were docked from wild-type turnover (PDB 9OTO) by superposition to mark the site and are not part of the deposited R341C model. Because the R341C turnover model is built only through residue 258, fewer site residues are shown. (B) Overlay of the wild-type and R324C turnover chain A active sites after superposition on chain A. ADP, both $Mg^{2+}$ ions and the surrounding side chains overlap nearly completely, consistent with R324C accumulating the same ADP-bound state as wild-type under turnover conditions.

**Table S1.** Cryo-EM data collection, refinement, and model validation statistics for all datasets.

| | WT MSX | R324C apo | R324C turnover | R324C MSX decamer | R324C MSX pentamer | R341C apo | R341C turnover | R341C MSX |
|---|---|---|---|---|---|---|---|---|
| **Data collection and processing** | | | | | | | | |
| EMDB / PDB ID | EMD-90477 / 40TY | EMD-90473 / 40TU | EMD-90474 / 40TV | EMD-90475 / 40TW | EMD-90476 / 40TX | EMD-90480 / 40UB | EMD-90479 / 40UA | EMD-90478 / 40TZ |
| Microscope | TFS Krios | TFS Krios | TFS Krios | TFS Krios | TFS Krios | TFS Krios | TFS Krios | TFS Krios |
| Detector | Gatan K3 | Gatan K3 | Gatan K3 | Gatan K3 | Gatan K3 | Gatan K3 | Gatan K3 | Gatan K3 |
| Magnification | 106,000 | 106,000 | 106,000 | 106,000 | 106,000 | 106,000 | 106,000 | 106,000 |
| Voltage (kV) | 300 | 300 | 300 | 300 | 300 | 300 | 300 | 300 |
| Electron exposure ($e^-/Å^2$) | 40 | 35 | 40 | 40 | 40 | 35 | 35 | 40 |
| Defocus range (μm) | −0.8 to −2.0 | −0.8 to −2.0 | −0.8 to −2.0 | −0.8 to −2.0 | −0.8 to −2.0 | −0.8 to −2.0 | −0.8 to −2.0 | −0.8 to −2.0 |
| Pixel size (Å) | 0.860 | 0.860 | 0.860 | 0.860 | 0.860 | 0.860 | 0.860 | 0.860 |
| Micrographs (no.) | 1,590 | 2,294 | 919 | 4,383 | 4,383 | 4,358 | 4,946 | 2,556 |
| Symmetry imposed | C5 | C5 | C5 | C5 | C5 | C5 | C5 | C5 |
| Initial particle images (no.) | 255,505 | 1,238,075 | 330,288 | 1,180,577 | 1,180,577 | 1,616,533 | 1,370,410 | 689,150 |
| Final particle images (no.) | 29,904 | 21,368 | 98,229 | 354,381 | 155,849 | 22,647 | 268,897 | 272,731 |
| Final / initial particles | 11.7% | 1.7% | 29.7% | 30.0% | 13.2% | 1.4% | 19.6% | 39.6% |
| Map resolution, FSC 0.143 (Å) | 2.50 | 2.78 | 2.45 | 2.21 | 2.49 | 2.68 | 2.21 | 2.18 |
| Map resolution, FSC 0.5 (Å) | 2.90 | 3.19 | 2.69 | 2.42 | 2.79 | 3.05 | 2.41 | 2.37 |
| Map sharpening B factor ($Å^2$) | -74.0 | -59.0 | -75.3 | -93.6 | -107.6 | -82.1 | -67.7 | -74.0 |
| **Refinement** | | | | | | | | |

| | | | | | | | | |
|---|---|---|---|---|---|---|---|---|
| Initial model used | PDB 9OTO | PDB 9OTO | PDB 9OTO | PDB 9OTO | PDB 9OTO | PDB 9OTO | PDB 9OTO | PDB 9OTO |
| Model resolution, FSC 0.5 (Å) | 2.74 | 3.10 | 2.74 | 2.68 | 2.68 | 2.98 | 2.40 | 2.41 |
| Non-H atoms | 29,890 | 29,420 | 29,680 | 29,510 | 14,795 | 22,120 | 17,980 | 29,840 |
| Protein residues | 3,720 | 3,720 | 3,720 | 3,670 | 1,840 | 2,890 | 2,280 | 3,720 |
| Ligands | ADP 10, P3S 10, $Mg^{2+}$ 30 | none | ADP 10, $Mg^{2+}$ 20 | ADP 10, P3S 10, $Mg^{2+}$ 30 | ADP 5, P3S 5, $Mg^{2+}$ 15 | none | none | ADP 10, P3S 10, $Mg^{2+}$ 30 |
| Mean B factor, protein ($Å^2$) | 102.6 | 131.4 | 116.0 | 92.3 | 109.8 | 119.6 | 103.5 | 95.0 |
| Mean B factor, ligand ($Å^2$) | 97.3 | none | 135.8 | 61.9 | 104.8 | none | none | 101.2 |
| R.m.s. deviations: bond lengths (Å) | 0.005 | 0.004 | 0.007 | 0.009 | 0.006 | 0.005 | 0.002 | 0.002 |
| R.m.s. deviations: bond angles (°) | 0.81 | 0.92 | 1.11 | 1.15 | 1.13 | 0.97 | 0.46 | 0.54 |
| **Validation** | | | | | | | | |
| MolProbity score | 1.18 | 1.31 | 1.52 | 1.27 | 1.12 | 1.59 | 0.93 | 1.12 |
| Clashscore | 1.29 | 1.97 | 3.11 | 1.69 | 1.01 | 2.73 | 1.17 | 2.19 |
| Rotamer outliers (%) | 1.31 | 1.37 | 1.57 | 1.46 | 1.49 | 1.67 | 1.37 | 0.77 |
| CaBLAM outliers (%) | 2.0 | 2.6 | 2.0 | 1.9 | 1.4 | 0.4 | 0.5 | 2.1 |
| Ramachandran favored (%) | 96.41 | 96.32 | 96.11 | 96.56 | 96.87 | 94.78 | 98.00 | 97.32 |
| Ramachandran allowed (%) | 3.59 | 3.68 | 3.89 | 3.44 | 3.13 | 5.22 | 2.00 | 2.68 |
| Ramachandran outliers (%) | 0.00 | 0.00 | 0.00 | 0.00 | 0.00 | 0.00 | 0.00 | 0.00 |
| Model-map CC (mask) | 0.93 | 0.89 | 0.91 | 0.92 | 0.92 | 0.89 | 0.92 | 0.91 |
| Q-score (all atoms) | 0.610 | 0.533 | 0.594 | 0.630 | 0.600 | 0.556 | 0.627 | 0.632 |
| Atom inclusion at recommended contour | 0.71 | 0.60 | 0.91 | 0.74 | 0.94 | 0.73 | 0.88 | 0.91 |
